# Physical separation unmasks vocal communication deficits in Fragile X mice

**DOI:** 10.64898/2026.12.21.775795

**Authors:** Julia Freitag, Thorsten Becker, Daniel Breslav, Virginia Baatz, Ursula Koch

## Abstract

Fragile X syndrome (FXS), the most common monogenic cause of intellectual disability and a frequent contributor to autism spectrum disorder, is associated with altered sensory processing and impairments in social communication. Vocal behaviour in *Fmr1* knockout (KO) mice, a widely used model of FXS, has been extensively studied. However, reported genotype-dependent alterations in ultrasonic vocalizations (USVs) have been relatively subtle and inconsistent, particularly during conventional social interaction paradigms. Here, we investigated whether a more complex social interaction context reveals previously undetected alterations in vocal behaviour.

Vocalizations of male–female dyads of adult male *Fmr1* KO mice and wildtype (WT) littermates and female WT mice were recorded during free interaction and during separation by a translucent divider restricting direct physical interaction while allowing other sensory contact. Vocalizations were detected and analysed, including assessment of call number, acoustic features, repertoire composition, and temporal organization of calls.

During free interaction, WT and *Fmr1* KO mice primarily emitted USVs above 50kHz. In contrast, divider separation revealed pronounced genotype differences. WT dyads continued emitting many conventional USVs whereas *Fmr1* KO mice emitted predominantly low-frequency calls (2-32kHz). Divider separation of dyads also revealed genotype-dependent differences in vocal repertoire composition and bout organization.

These findings demonstrate that social context strongly influences the expression of vocal phenotypes in *Fmr1* KO mice. Rather than representing a general reduction in vocal output, *Fmr1* deficiency alters vocal communication dependent on social context, characterized by reduced emission of conventional USVs and preservation of lower-frequency vocalizations.

## Introduction

Fragile X syndrome (FXS) is the most common inherited form of intellectual disability and autism spectrum disorders (Hunter et al., 2014; Genovese and Butler, 2025). FXS arises from an expansion of over 200 CGG repeats in the *FMR1* gene, causing its silencing and loss of fragile X messenger ribonucleotide protein (FMRP). FMRP regulates the translation of many mRNAs involved in neuronal synapse development and maintenance (Hagerman et al., 2017). Symptoms vary among individuals with FXS, and males are typically more severely affected than females due to the X-chromosomal location of the *FMR1* gene (Hagerman et al., 1992). Speech and communication deficits are key symptoms in many people with Fragile X Syndrome (Hoffmann, 2022). This includes delayed speech development in all areas of receptive and expressive language as well as deficits in speech sounds. Especially pragmatic language use, such as use of language in different social contexts, is one of the core deficits in people with FXS. This includes reduced speech production and increased repetitiveness of syllables and words in specific situations (Belser and Sudhalter, 2001; Hilvert et al., 2020; Hoffmann, 2022).

Several studies have addressed acoustic communication in Fragile X mouse models in different developmental stages. Mouse pups, which produce USVs when separated from the litter, exhibit only minor deficits in call rate and spectro-temporal features induced by FMRP loss (Spencer et al., 2011; Roy et al., 2012; Lai et al., 2014; Giua et al., 2024). Adult *Fmr1* knockout (KO) mice display alterations in the spectral–temporal structure, phrase composition, and emission rate of ultrasonic vocalizations (USVs) across social and courtship contexts (Belagodu et al., 2016; Hodges et al., 2017). Several of these deficits can be mitigated through pharmacological or genetic interventions, including treatment with minocycline, inhibition of matrix metalloproteinases (MMPs), or *Fmr1* gene rescue (Rotschafer et al., 2012; Gholizadeh et al., 2014; Toledo et al., 2019). Nevertheless, reported USV abnormalities in FXS models remain heterogeneous, likely caused by differences in animal age, genetic background, and/or methodological approaches used to record and classify calls (Premoli et al., 2023).

Social context is a key determinant of USV emission in mouse behavior. Call rate and acoustic structure depend strongly on the sex composition of the interacting dyad: same-sex pairs typically emit fewer and simpler calls than opposite-sex pairs in mating contexts (Zala et al., 2017; Sangiamo et al., 2020). Consequently, most studies investigating USV phenotypes in FXS have focused on mating encounters, which reliably elicit abundant, male-dominated vocalizations (Sterling et al., 2023). We recently demonstrated that the behavioral context in which two mice interact strongly shapes their vocal repertoire. When same-sex dyads were separated by a perforated divider permitting only limited tactile contact, they mainly produced a distinct class of low-frequency vocalizations (<32 kHz) and noisy calls with mainly noisy features. In contrast, the same pairs emitted typical USVs during direct physical interaction (Breslav et al., 2026).

Understanding how social context shapes USV patterns is therefore essential for interpreting vocalization phenotypes in FXS models and for disentangling genetic effects from normative, context-dependent variation. The present study investigated to what extent abnormalities in vocalization patterns in FXS mice are dependent on the social context. We recorded vocalizations of opposite-sex dyads in the ultrasonic and audible frequency range during direct encounter and when separated by a divider. Comparing WT and FXS mice we found a severe genotype effect when mice were separated, whereas only minor differences in vocalization number and features were observed during direct interaction.

## Methods

### Experimental animals

All experimental procedures were approved by the State Office for Health and Social Affairs Berlin (Lageso, Berlin) under the animal license numbers “G0045/22” and “G0276/18”. The FVB.129P2-Pde6b^+^ Tyr^c-ch^/AntJ strain (strain no. 004828; Jackson Laboratories, USA) and FVB.129P2-Pde6b^+^ Tyr^c-ch^/AntJ Fmr1tm1Cgr/J (strain no. 004624; Jackson Laboratories, USA) were selected because these mice do not exhibit retinal degeneration or early-onset, high-frequency hearing loss, making them particularly suitable for behavioral and vocalization studies (Errijgers et al., 2007; Ho et al., 2014; Garcia-Pino et al., 2017). Founding breeders were obtained from Jackson Laboratories and subsequently maintained in-house at the animal facility of Freie Universität Berlin. Animals were group-housed (two to four per cage) in standardized Type II L cages under a 12:12 h light–dark cycle (lights on at 3:00 a.m.) at a controlled temperature of 22 ± 1 °C and relative humidity of 45–65%. Food and water were available ad libitum. To avoid habituation effects vocalization were recorded in two different cohorts of animals for the two experimental conditions. The age of the animals was between postnatal day (P)66 and P124 (median age: WT: P75 n=12, KO: 74 n=12) in experiments when mice were together in the arena and P67 to P89 (median age: WT: P70 n=6; KO: P79 n=5) when mice were separated by a divider.

### Experimental Setup

Behavioral experiments were conducted in two different custom-built arenas made of Macrolon©. When mice were together, an arena (30,5×30,5×30cm) was used. The second arena (26×40×30cm), which was used for separation experiments, was divided into two equally sized compartments by a transparent Plexiglas© wall. The divider featured a perforated section (8.5 cm x 24 cm (HxB)) at the bottom with holes of 0,5 cm diameter. Hence, the two mice could engage with each other using auditory, visual, and olfactory cues, while the exchange of somatosensory cues was severely limited (Hoier et al., 2016; Pessoa et al., 2022). The arenas were placed within a sound-attenuated chamber (METRIS-Systems, Hoofddorp, Netherlands) during the experiments. Video recordings were captured at 30 fps using EthoVision XT software (Noldus, Wageningen, Netherlands) and a Brio Ultra HD Pro Webcam (Logitech, Apples, Switzerland) mounted 35 cm above the arena for monitoring during experiments. Audio signals were recorded using a microphone (CM16 Avisoft-Bioacoustics) positioned 30 cm above the arena. The microphone was connected to an CMPA40-5V amplifier (Avisoft Bioacoustics) and the signal was digitized with a sample rate of 384 kHz using an ADI-2-Pro analog-to-digital converter (RME, Haimhausen, Germany) and the Avisoft-RECORDER software (Avisoft Bioacoustics, Glienicke, Germany).

Mice underwent a two-day habituation protocol prior to the experiments. On the first day, the animals were transferred to the experimental room for one hour while remaining in their home cages, with food and water provided ad libitum. On the second day, the animals were again habituated to the experimental room for one hour before being individually placed into one of the arena compartments for a 20-minute habituation period. After this, they were returned to their home cages.

Before the experiment, the animals were habituated again to the experimental room for one hour in their home cages. Following this, two individuals were transferred to the test arena and placed either each in one of the compartments or, if together, the female mouse was placed first before the male mouse. The female mouse was in estrous in the mating context. The arena was then positioned inside the sound-attenuated chamber, and video and audio recordings were collected continuously for 15 minutes. When mice were placed together in the arena, audio and video was recorded for only 6 minutes. Then mice were separated to avoid copulation.

### Vocalization Analysis

Audio recordings were analysed by creating spectrograms from the original wav files using DeepSqueak 3.1.0, a MATLAB-based platform for detecting and visually illustrating bioacoustic signals (Coffey et al., 2019). Vocalizations were initially detected using the Mouse Detector YOLO2 convolutional neural network, which effectively identifies ultrasonic vocalizations (USVs) but is less sensitive to detect lower-frequency calls. All automatically detected vocalizations were manually reviewed and corrected. Detection boxes were redrawn to precisely match the vocalization contours, ensuring they covered the entire spectral morphology. Vocalizations missed by automatic detection were manually added by drawing detection boxes around the call contours in the spectrogram. For noisy vocalizations without clear spectral morphology, and vocalizations of low frequency (<32 kHz) with multiple harmonics, detection boxes were drawn around the entire signal. To distinguish vocalizations from movement-induced noise, we used multiple verification criteria: presence of tonal call contours in the spectrogram, regular production patterns in bouts similar to previously observed vocal sequences, and additional audio playback verification using DeepSqueak’s down sampling feature (factor of 20). Low-frequency vocalizations were additionally tested for acoustic features, such as downward and upward sweeps or frequency steps, similar features observed in traditional USVs.

For classification, the spectral and temporal parameters (Peak Frequency, Call Length, Attenuation) of the detected vocalizations were exported from DeepSqueak. Bandwidth was extracted by modifying the DeepSqueak CalculateStats.m function to extract the frequency bounds of the user-drawn box surrounding the call contours. Vocalizations were initially sorted into four major categories based on their peak frequency: Low Frequency Vocalizations (LFVs, <32 kHz), Middle Frequency Vocalizations (MFVs, 32–50 kHz), Ultrasound Vocalizations (USVs, >50 kHz), and Noisy vocalizations. Noisy calls were identified manually based on their broad bandwidth and spectral appearance.

Further classification of tonal calls into 9 distinct subcategories was based on call morphology, pitch modulation, and duration, following and adapting established categorization schemes from previous studies (Branchi et al., 1998; Holy and Guo, 2005; Scattoni et al., 2008). Representative examples for each call are shown as spectrograms with a short description in Figure 1. These subtypes included: Upward, Downward, Flat, Short, 1-Step, 2-Step, Chevron, Reversed Chevron, Complex and Noisy calls. Calls that did not clearly fit any of these defined categories were labelled as “Undefined”.

**Fig. 1.**
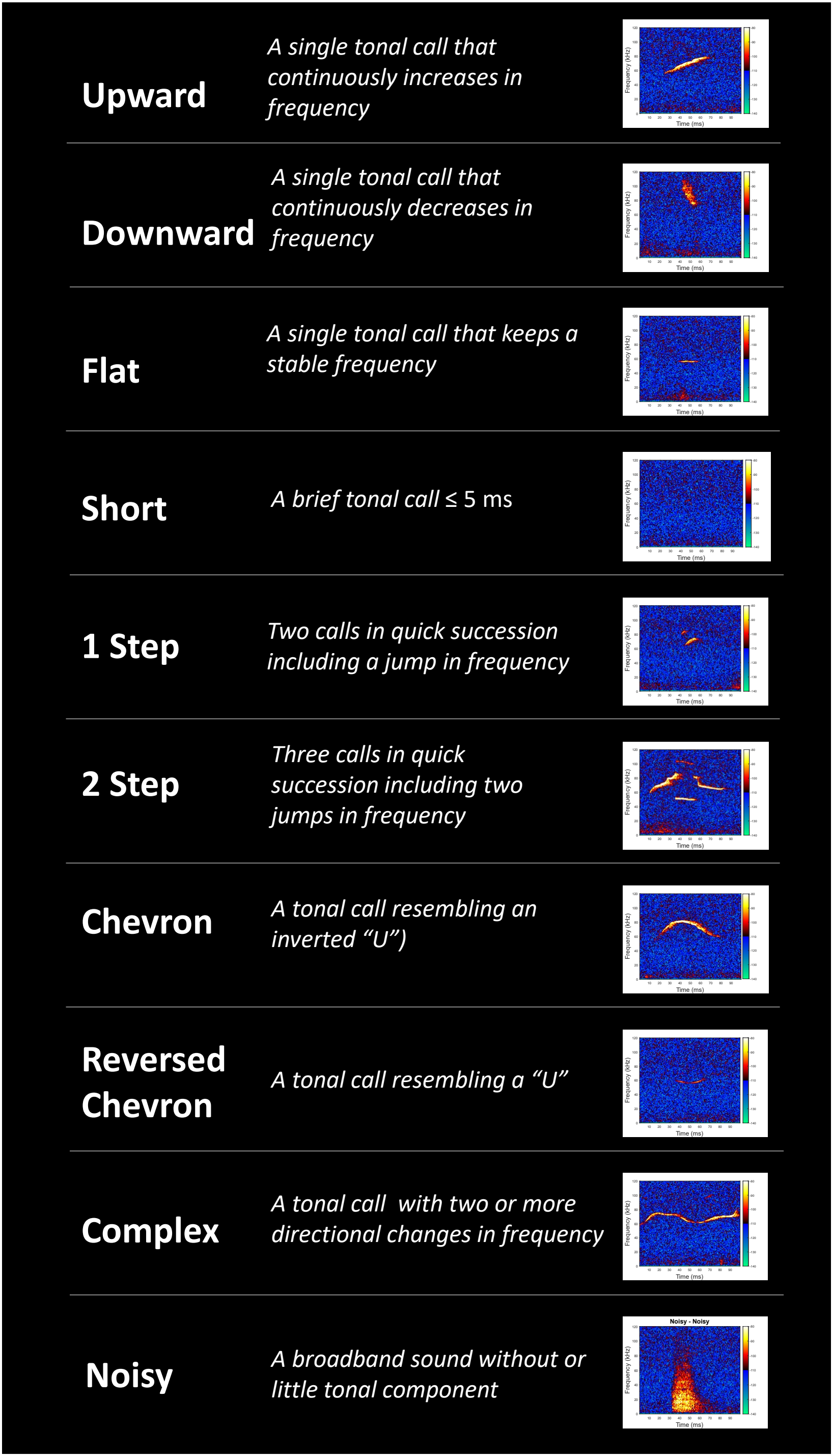
Classification system of ultrasonic vocalization (USV) types and example spectrograms. Then call types were used to manually label each vocalization independent of peak frequency throughout the experiment. For each call type a brief description is provided together with a representative spectrogram (frequency (kHz) vs. time (ms); colour indicates sound intensity in dB). Classification of vocalization types was according to Scattoni et al. (2008).

Transition matrices were constructed from vocalizations occurring within bouts, defined by inter-call intervals of <250 ms between consecutive calls. For each animal, transitions between categorized vocal elements were counted to generate a transition count matrix (M), where M_ij_ represents the number of transitions from call type i to j. This matrix was row-normalized to obtain a transition probability matrix (P), such that P_ij_ = M_ij_ / ∑j M_ij_; rows without outgoing transitions were set to zeros.

Call category and call type sequencing were quantified using transition probabilities, Shannon entropy, and repetitiveness measures.

Shannon entropy for each state i was calculated as H_i_ = −∑_j_ P_ij_ log2(P_ij_), excluding zero probabilities.

Mean entropy per animal was computed as H̄ = (1/N) ∑_i_ H_i_, where N is the number of call types, providing an estimate of average transition uncertainty across the repertoire.

### Statistical Analyses

Data visualization and statistical analyses were performed in R-Studio (4.4.1) and suitable packages. Two-way (rm)ANOVAs and Kruskal-Wallis Rank Sum tests were used to determine significant main effects of genotype and USV-type or -category, depending on normality as determined by the Shapiro-Wilks test and visual inspection of outliers, with Tukey-corrected post-hoc comparisons when applicable. For rmANOVA Mauchley’s test of sphericity and Greenhouse-Geiger correction were applied. Welch’s t-tests or Wilcoxon Rank Sum tests were used for single comparisons, depending on the normality. For testing the vocal repertoire of different vocalization subtypes, ART-ANOVA with the posthoc-test emeans was conducted. Statistics tables are included with each figure. All statistical values are reported as mean ± standard deviation (SD), unless otherwise stated. Statistics of each figure is supplied in separate tables.

## Results

Mice with Fragile X syndrome (FXS) show impairments in vocal communication, yet the reported severity of these deficits varies markedly across studies, ranging from no detectable impairment to pronounced vocal abnormalities (Rotschafer et al., 2012; Oddi et al., 2015; Belagodu et al., 2016; Hodges et al., 2017). Although the use of different FXS mouse models may contribute to these discrepancies, the behavioural context in which vocalizations were assessed also differed between studies. To determine whether the level of social interaction influences the expression of vocal communication deficits in FXS mice, we examined their vocal behaviour across two controlled interaction contexts. First, opposite-sex dyads with males of both genotypes and WT females were recorded in an arena that permitted unrestricted social interaction. In a second set of experiments, a different cohort of opposite-sex mouse dyads were separated by a transparent divider containing holes with 0.5 cm diameter that allowed only limited physical interaction, but olfactory and acoustic access. According to previous studies with opposite sex-interaction, the majority of vocalizations (>90%) are emitted by males and thus by the two different genotypes (Waidmann et al., 2025). We compared vocalization patterns between genotypes within each behavioural context, including call rate and acoustic features such as peak frequency, duration, and bandwidth. In addition, we determined call types and analysed call features and call type sequencing within bouts. This approach allowed us to identify conditions under which vocal impairments in FXS mice become more or less apparent.

### FXS mice show reduced call rate and peak frequency during separation, but not during direct interaction

During free social interaction, both WT and FXS mice emitted predominantly ultrasonic vocalizations (USVs) with peak frequencies around 70 kHz, while only a few vocalizations in the lower frequency range (<10 kHz) were detected, mainly during the latter half of the encounter (Fig. 2A1, B1). When direct interaction was restricted by a divider, this vocalization pattern changed profoundly. WT mice continued to produce calls primarily above 50 kHz throughout the duration of the experiment, nevertheless a higher proportion of calls exhibited peak frequencies near 10–20 kHz. In contrast, FXS mice vocalized far less compared to WT mice throughout the duration of the experiment and peak frequencies of the majority of vocalizations were below 32kHz in FXS mice (Fig.2A2, B2). These low frequency vocalizations resemble those recently reported in only same-sex interactions when separated. Vocalizations were categorized based on their peak frequency and spectral features into four groups according to previous results from experiments with same-sex dyads separated by a divider (Breslav et al., 2026). Low frequency vocalizations (LFVs: >2 to <32kHz), middle frequency vocalizations (MFVs: >32kHz to 50kHz) and ultrasonic vocalizations (USVs: >50kHz) were classified solely according to their peak frequency. A fourth category of calls, termed “noisy” calls, was defined based on their broadband spectrum lacking clear harmonic components (see methods).

**Fig. 2.**
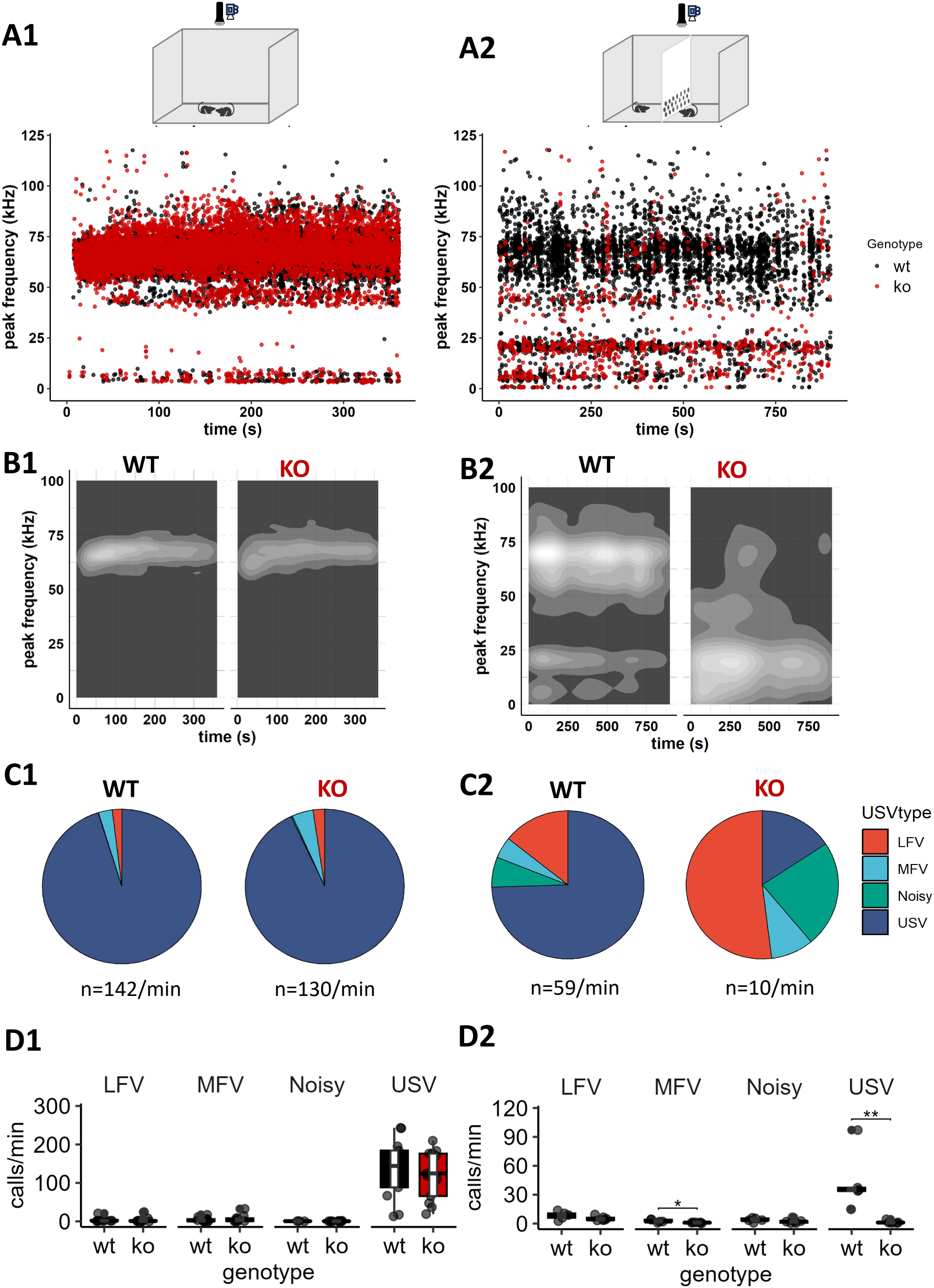
Vocalizations separated by peak frequency of opposite sex dyads during direct interaction (left column) and when separated by divider (right column). A) peak frequency versus experimental time for each vocalization (dot) when mice were freely interacting (A1) and separated by a divider with holes at the bottom (A2). Vocalizations emitted by WT mice in black and of *Fmr1* KO mice in red. B) same data (peak frequency versus experimental time) displayed as density plots separately for WT and *Fmr1* KO mice when mice were united (B1) and mice were separated (B2). C) Pie Charts of relative proportion of vocalizations of WT and *Fmr1* KO mice separated by peak frequency with LFVs (2-32kHz) (red), MFVs (32-40kHz) (light blue) and USVs (>50kHz) (dark blue) and calls labelled as broadband noisy calls (green) when mice were united (C1) or separated (C2). D) Boxplots of call frequency (calls/min) of the same call classes as above for WT and *Fmr1* KO mice for mice united (D1) and separated (D2). Call frequency was significantly smaller for MFVs and USVs only when mice were separated. Each dot represents the call rate of one mouse dyad. *** p<0.001 ** p<0.01 * p<0.05, Data were analysed using repeated measure ANOVA with Tukey posthoc comparison. Complete statistical results are in Table 1

During direct interaction, both WT and FXS mice emitted predominantly USVs (>90%) and only a small number of LFVs and MFVs (Fig. 2C1). Large genotype dependent differences in vocalization types emerged when mice were separated by a divider. In this behavioural setting WT mice continued to vocalize mainly with USVs (71 ± 13%) and to a smaller proportion with LFVs (16 ± 9%), MFVs (5 ± 1%) and noisy calls (8± 13%). In contrast, FXS mice emitted mostly LFVs (52 ± 11%) and to a lesser extent USVs (16 ± 15%), MFVs (10± 5%) and noisy calls (22± 14%) (Fig. 2C2).

Neither the total call rate (WT: 142 ± 76, KO: 130 ± 65; p = 0.66), nor the relative distribution of call categories (Fig. 2D1, Table 1) was significantly different between WT and FXS mice when the mice directly interacted whereas separation of mouse dyads caused a significant reduction in overall call rate in FXS mice (WT:59 ± 34, KO: 10 ± 4; p = 0.03, Table 1). Moreover, when separated the number of USVs and MFVs was significantly lower in FXS KO mice (MFV: WT: 2.7 ± 1.5 calls/min, KO: 0.9± 0.4 calls/min, p = 0.02; USV: WT: 43.6 ± 31.2, KO: 1.6 ± 1.5, p = 0.009), while the number of LFVs and Noisy was not different between genotypes (LFV: WT: 8.4 ± 4.3, KO: 5.3 ± 2.4, p = 0.16; noisy: WT: 3.6 ± 2, KO: 2.4 ± 2.2 calls/min, p = 0.28) (Fig. 2D2, Table 1). However, noisy calls were detected only in 3 out of 13 WT animals, whereas 10 out of 13 KO animals produced noisy calls when animals were allowed to interact (Table 1).

**Table 1 (Fig. 2).**

| **D) Call rate/min (united):** |  |  |  |  |  |  |  |  |  |
| **1. Descriptive Statistics:** |  |  |  |  |  |  |  |  |  |
| **USVtype** | **genotype** | **Mean** | **SD** | **N** |  |  |  |  |  |
|---|---|---|---|---|---|---|---|---|---|
| LFV | wt | 4 | 6.435578 | 9 |  |  |  |  |  |
| LFV | ko | 3.651515 | 7.134601 | 11 |  |  |  |  |  |
| MFV | wt | 4.361111 | 5.364885 | 12 |  |  |  |  |  |
| MFV | ko | 6.621212 | 9.655192 | 11 |  |  |  |  |  |
| Noisy | wt | 0.5 | 0.333333 | 3 |  |  |  |  |  |
| Noisy | ko | 0.483333 | 0.419067 | 10 |  |  |  |  |  |
| USV | wt | 135.5128 | 74.03019 | 13 |  |  |  |  |  |
| USV | ko | 121.0641 | 62.41355 | 13 |  |  |  |  |  |
| **2. Shapiro-Wilk Test** |  |  |  |  |  |  |  |  |  |
| **genotype** | **USVtype** | **Shapiro_p** |  |  |  |  |  |  |  |
| wt | LFV | 6.22E-05 |  |  |  |  |  |  |  |
| wt | MFV | 0.006649 |  |  |  |  |  |  |  |
| wt | Noisy | 1 |  |  |  |  |  |  |  |
| wt | USV | 0.606123 |  |  |  |  |  |  |  |
| ko | LFV | 5.32E-06 |  |  |  |  |  |  |  |
| ko | MFV | 0.00043 |  |  |  |  |  |  |  |
| ko | Noisy | 0.007216 |  |  |  |  |  |  |  |
| ko | USV | 0.360951 |  |  |  |  |  |  |  |
| **3. Repeated measure ANOVA** |  |  |  |  |  |  |  |  |  |
| **Effect** | **DFn** | **DFd** | **F** | **p** | **p<.05** | **pes** |  |  |  |
| genotype | 1 | 6 | 0.232 | 0.647 |  | 0.037 |  |  |  |
| USVtype | 1.12 | 6.7 | 7.074 | 0.032 | * | 0.541 |  |  |  |
| genotype:USVtype | 1.12 | 6.7 | 0.254 | 0.656 |  | 0.041 |  |  |  |
| **4. Tukey PostHoc** |  |  |  |  |  |  |  |  |  |
| **USVtype** | **term** | **group1** | **group2** | **null.value** | **estimate** | **conf.low** | **conf.high** | **p.adj** | **p.adj.signif** |
| LFV | genotype | wt | ko | 0 | -0.34848 | -6.80062 | 6.103649 | 0.911 | ns |
| MFV | genotype | wt | ko | 0 | 2.260101 | -4.43414 | 8.954344 | 0.49 | ns |
| Noisy | genotype | wt | ko | 0 | -0.01667 | -0.60321 | 0.56988 | 0.951 | ns |
| USV | genotype | wt | ko | 0 | -14.4487 | -69.876 | 40.97857 | 0.596 | ns |
| **D) Call rate/min (separated):** |  |  |  |  |  |  |  |  |  |
| **1. Descriptive Statistics:** |  |  |  |  |  |  |  |  |  |
| **USVtype** | **genotype** | **Mean** | **SD** | **N** |  |  |  |  |  |
| LFV | wt | 8.36 | 4.268906 | 5 |  |  |  |  |  |
| LFV | ko | 5.266667 | 2.378422 | 6 |  |  |  |  |  |
| MFV | wt | 2.72 | 1.545891 | 5 |  |  |  |  |  |
| MFV | ko | 0.922222 | 0.361273 | 6 |  |  |  |  |  |
| Noisy | wt | 3.84 | 2.036664 | 5 |  |  |  |  |  |
| Noisy | ko | 2.355556 | 2.206925 | 6 |  |  |  |  |  |
| USV | wt | 43.58667 | 31.21732 | 5 |  |  |  |  |  |
| USV | ko | 1.588889 | 1.464493 | 6 |  |  |  |  |  |
| **2. Shapiro-Wilk Test** |  |  |  |  |  |  |  |  |  |
| **genotype** | **USVtype** | **Shapiro_p** |  |  |  |  |  |  |  |
| wt | LFV | 0.990334 |  |  |  |  |  |  |  |
| wt | MFV | 0.523985 |  |  |  |  |  |  |  |
| wt | Noisy | 0.631248 |  |  |  |  |  |  |  |
| wt | USV | 0.067191 |  |  |  |  |  |  |  |
| ko | LFV | 0.164266 |  |  |  |  |  |  |  |
| ko | MFV | 0.241264 |  |  |  |  |  |  |  |
| ko | Noisy | 0.115148 |  |  |  |  |  |  |  |
| ko | USV | 0.011656 |  |  |  |  |  |  |  |
| **3. Repeated measure ANOVA** |  |  |  |  |  |  |  |  |  |
| **Effect** | **DFn** | **DFd** | **F** | **p** | **p<.05** | **pes** |  |  |  |
| genotype | 1 | 9 | 11.944 | 0.007 | * | 0.57 |  |  |  |
| USVtype | 1.04 | 9.32 | 9.447 | 0.012 | * | 0.512 |  |  |  |
| genotype:USVtype | 1.04 | 9.32 | 10.249 | 0.01 | * | 0.532 |  |  |  |
| **4. Tukey PostHoc** |  |  |  |  |  |  |  |  |  |
| **USVtype** | **term** | **group1** | **group2** | **null.value** | **estimate** | **conf.low** | **conf.high** | **p.adj** | **p.adj.signif** |
| LFV | genotype | wt | ko | 0 | -3.09333 | -7.68618 | 1.499511 | 0.162 | ns |
| MFV | genotype | wt | ko | 0 | -1.79778 | -3.25688 | -0.33867 | 0.0211 | * |
| Noisy | genotype | wt | ko | 0 | -1.48444 | -4.40614 | 1.437255 | 0.28 | ns |
| USV | genotype | wt | ko | 0 | -41.9978 | -70.5447 | -13.4509 | 0.00883 | ** |

These findings demonstrate that call rate and the range of peak frequency vocalizations are distinctly lowered in FXS mice compared to WT mice only when mice were separated, but not during direct interaction. This suggest that dependent on the behavioural context large genotype dependent differences in the peak frequency of calls may emerge which are absent in other behavioural conditions.

### The spectro-temporal features of calls differ between genotypes mainly when mice are separated

Peak frequency, duration, bandwidth and loudness of vocalizations are key features of mouse acoustic communication and are modulated according to behavioural state. A number of studies have analysed these acoustic features in Fragile X mice leading to controversial outcomes. To further investigate whether genotype dependent differences in spectral and temporal call features are dependent on the behavioural condition we extracted peak frequency, call duration, bandwidth and attenuation (rel. loudness) for calls separated by call class and analysed genotype dependent differences.

Genotype-dependent differences in average peak frequency within each call class were not detected when mice were freely interacting. When mice were separated by a divider only the peak frequency of MFVs was significantly lower for KO compared to WT animals (separated: MFV: WT: 44.9 ± 0.8 kHz, KO: 42.4 ± 2 kHz; p = 0.03) (Fig. 3A, Table 2). However, the distribution of peak frequencies of all individual calls (Fig. 3A, violin plots) showed that these distributions were non-Gaussian, suggesting that multiple call types were included in each call class.

**Fig. 3.**
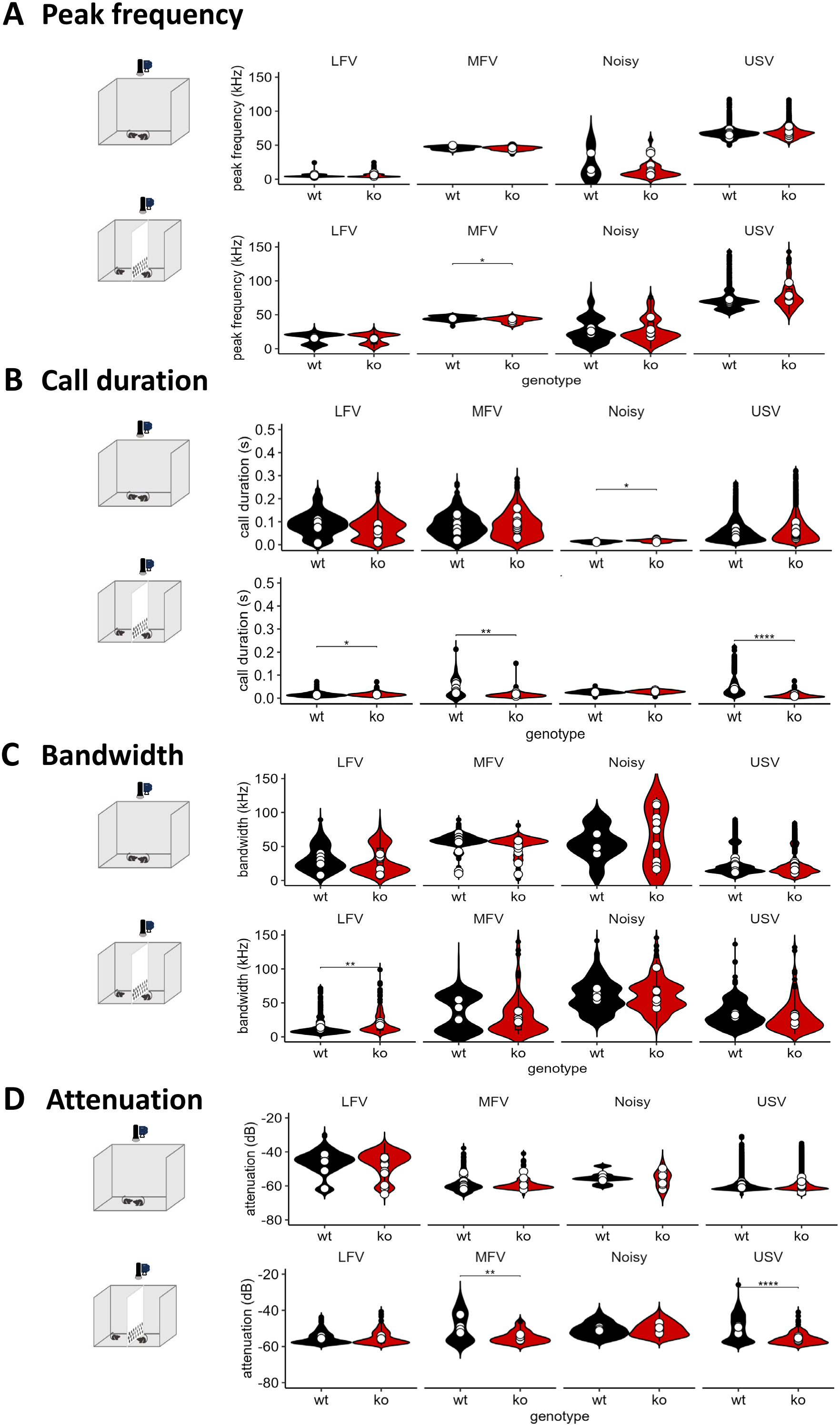
Acoustic features of the four different call classes (LFVs, MFVs, USVs, Noisy) for WT (black) and *Fmr1* KO (red) mice when mice were united (always *upper panel*) and separated (always *lower panel*). A) Distribution of peak frequencies separated by 4 different call classes. Only small differences were observed between genotypes. B) Distribution of call duration (in s) of various call classes for WT (black) and *Fmr1* KO (red) mice. LFVs, MFVs and USVs were significantly shorter only when mice were separated by a divider. C) Distribution of bandwidth (in kHz) of various call classes for WT (black) and *Fmr1* KO (red) mice. Bandwidth of calls was significantly broader only for LFVs when mice were separated. D) Attenuation of an inverse proxy of call loudness (in dB att.) of various call classes for WT (black) and *Fmr1* KO (red) mice. Each dot represents the average of one mouse dyad. **** p<0.0001, *** p<0.001 ** p<0.01, * p<0.05, Data were analysed using repeated measure ANOVA with Tukey posthoc test. Complete statistical results are in Table 2

**Table 2 (Fig. 3).**

| **A) Peak frequency (united):** |  |  |  |  |  |  |  |  |  |
| **1. Descriptive Statistics:** |  |  |  |  |  |  |  |  |  |
| **USVtype** | **genotype** | **Mean** | **SD** | **N** |  |  |  |  |  |
|---|---|---|---|---|---|---|---|---|---|
| LFV | wt | 5.399082 | 0.986854 | 9 |  |  |  |  |  |
| LFV | ko | 6.104812 | 1.683304 | 11 |  |  |  |  |  |
| MFV | wt | 47.212 | 1.610125 | 12 |  |  |  |  |  |
| MFV | ko | 45.75345 | 2.547741 | 11 |  |  |  |  |  |
| Noisy | wt | 20.60949 | 15.80757 | 3 |  |  |  |  |  |
| Noisy | ko | 15.61991 | 13.55753 | 10 |  |  |  |  |  |
| USV | wt | 66.31586 | 3.183071 | 13 |  |  |  |  |  |
| USV | ko | 67.77243 | 4.510199 | 13 |  |  |  |  |  |
| **2. Shapiro-Wilk Test** |  |  |  |  |  |  |  |  |  |
| **genotype** | **USVtype** | **Shapiro_p** |  |  |  |  |  |  |  |
| wt | LFV | 0.653716 |  |  |  |  |  |  |  |
| wt | MFV | 0.95584 |  |  |  |  |  |  |  |
| wt | Noisy | 0.326432 |  |  |  |  |  |  |  |
| wt | USV | 0.553269 |  |  |  |  |  |  |  |
| ko | LFV | 0.081648 |  |  |  |  |  |  |  |
| ko | MFV | 0.330071 |  |  |  |  |  |  |  |
| ko | Noisy | 0.002858 |  |  |  |  |  |  |  |
| ko | USV | 0.719009 |  |  |  |  |  |  |  |
| **3. Repeated measure ANOVA** |  |  |  |  |  |  |  |  |  |
| **Effect** | **DFn** | **DFd** | **F** | **p** | **p<.05** | **pes** |  |  |  |
| genotype | 1 | 6 | 0.635 | 0.456 |  | 0.096 |  |  |  |
| USVtype | 1.28 | 7.65 | 49.28 | 8.93E-05 | * | 0.891 |  |  |  |
| genotype:USVtype | 1.28 | 7.65 | 0.451 | 0.568 |  | 0.07 |  |  |  |
| **4. Tukey PostHoc** |  |  |  |  |  |  |  |  |  |
| **USVtype** | **term** | **group1** | **group2** | **null.value** | **estimate** | **conf.low** | **conf.high** | **p.adj** | **p.adj.signif** |
| LFV | genotype | wt | ko | 0 | 0.70573 | -0.63204 | 2.043502 | 0.282 | ns |
| MFV | genotype | wt | ko | 0 | -1.45855 | -3.28954 | 0.372446 | 0.112 | ns |
| Noisy | genotype | wt | ko | 0 | -4.98957 | -25.2644 | 15.28522 | 0.599 | ns |
| USV | genotype | wt | ko | 0 | 1.456575 | -1.70337 | 4.616525 | 0.351 | ns |
| **A) Peak frequency (separated):** |  |  |  |  |  |  |  |  |  |
| **1. Descriptive Statistics:** |  |  |  |  |  |  |  |  |  |
| **USVtype** | **genotype** | **Mean** | **SD** | **N** |  |  |  |  |  |
| LFV | wt | 15.23754 | 1.082268 | 5 |  |  |  |  |  |
| LFV | ko | 15.04354 | 0.837084 | 6 |  |  |  |  |  |
| MFV | wt | 44.81473 | 0.804686 | 5 |  |  |  |  |  |
| MFV | ko | 42.37161 | 2.024604 | 6 |  |  |  |  |  |
| Noisy | wt | 25.95501 | 3.053066 | 5 |  |  |  |  |  |
| Noisy | ko | 27.19948 | 10.09488 | 6 |  |  |  |  |  |
| USV | wt | 69.98133 | 1.935298 | 5 |  |  |  |  |  |
| USV | ko | 78.78409 | 9.63687 | 6 |  |  |  |  |  |
| **2. Shapiro-Wilk Test** |  |  |  |  |  |  |  |  |  |
| **genotype** | **USVtype** | **Shapiro_p** |  |  |  |  |  |  |  |
| wt | LFV | 0.185731 |  |  |  |  |  |  |  |
| wt | MFV | 0.855057 |  |  |  |  |  |  |  |
| wt | Noisy | 0.626024 |  |  |  |  |  |  |  |
| wt | USV | 0.879102 |  |  |  |  |  |  |  |
| ko | LFV | 0.640428 |  |  |  |  |  |  |  |
| ko | MFV | 0.369659 |  |  |  |  |  |  |  |
| ko | Noisy | 0.11091 |  |  |  |  |  |  |  |
| ko | USV | 0.042362 |  |  |  |  |  |  |  |
| **3. Repeated measure ANOVA** |  |  |  |  |  |  |  |  |  |
| **Effect** | **DFn** | **DFd** | **F** | **p** | **p<.05** | **pes** |  |  |  |
| genotype | 1 | 9 | 1.043 | 0.334 |  | 0.104 |  |  |  |
| USVtype | 1.97 | 17.72 | 266.531 | 6.57E-14 | * | 0.967 |  |  |  |
| genotype:USVtype | 1.97 | 17.72 | 2.384 | 0.122 |  | 0.209 |  |  |  |
| **4. Tukey PostHoc** |  |  |  |  |  |  |  |  |  |
| **USVtype** | **term** | **group1** | **group2** | **null.value** | **estimate** | **conf.low** | **conf.high** | **p.adj** | **p.adj.signif** |
| LFV | genotype | wt | ko | 0 | -0.194 | -1.50062 | 1.112607 | 0.745 | ns |
| MFV | genotype | wt | ko | 0 | -2.44312 | -4.63695 | -0.24928 | 0.0328 | * |
| Noisy | genotype | wt | ko | 0 | 1.244468 | -9.43276 | 11.92169 | 0.798 | ns |
| USV | genotype | wt | ko | 0 | 8.802761 | -1.19387 | 18.79939 | 0.0775 | ns |
| **B) Call duration (united):** |  |  |  |  |  |  |  |  |  |
| **1. Descriptive Statistics:** |  |  |  |  |  |  |  |  |  |
| **USVtype** | **genotype** | **Mean** | **SD** | **N** |  |  |  |  |  |
| LFV | wt | 0.063947 | 0.041804 | 9 |  |  |  |  |  |
| LFV | ko | 0.043767 | 0.030304 | 11 |  |  |  |  |  |
| MFV | wt | 0.078727 | 0.034145 | 12 |  |  |  |  |  |
| MFV | ko | 0.086411 | 0.033251 | 11 |  |  |  |  |  |
| Noisy | wt | 0.012163 | 0.000499 | 3 |  |  |  |  |  |
| Noisy | ko | 0.017805 | 0.003547 | 10 |  |  |  |  |  |
| USV | wt | 0.050724 | 0.01042 | 13 |  |  |  |  |  |
| USV | ko | 0.058024 | 0.018633 | 13 |  |  |  |  |  |
| **2. Shapiro-Wilk Test** |  |  |  |  |  |  |  |  |  |
| **genotype** | **USVtype** | **Shapiro_p** |  |  |  |  |  |  |  |
| wt | LFV | 0.034851 |  |  |  |  |  |  |  |
| wt | MFV | 0.76203 |  |  |  |  |  |  |  |
| wt | Noisy | 0.501609 |  |  |  |  |  |  |  |
| wt | USV | 0.732707 |  |  |  |  |  |  |  |
| ko | LFV | 0.047883 |  |  |  |  |  |  |  |
| ko | MFV | 0.459752 |  |  |  |  |  |  |  |
| ko | Noisy | 0.520501 |  |  |  |  |  |  |  |
| ko | USV | 0.866229 |  |  |  |  |  |  |  |
| **3. Repeated measure ANOVA** |  |  |  |  |  |  |  |  |  |
| **Effect** | **DFn** | **DFd** | **F** | **p** | **p<.05** | **pes** |  |  |  |
| genotype | 1 | 6 | 1.132 | 0.328 |  | 0.159 |  |  |  |
| USVtype | 1.65 | 9.9 | 8.897 | 0.008 | * | 0.597 |  |  |  |
| genotype:USVtype | 1.65 | 9.9 | 1.076 | 0.364 |  | 0.152 |  |  |  |
| **4. Tukey PostHoc** |  |  |  |  |  |  |  |  |  |
| **USVtype** | **term** | **group1** | **group2** | **null.value** | **estimate** | **conf.low** | **conf.high** | **p.adj** | **p.adj.signif** |
| LFV | genotype | wt | ko | 0 | -0.02018 | -0.05405 | 0.013695 | 0.227 | ns |
| MFV | genotype | wt | ko | 0 | 0.007684 | -0.02159 | 0.036958 | 0.591 | ns |
| Noisy | genotype | wt | ko | 0 | 0.005642 | 0.000982 | 0.010301 | 0.022 | * |
| USV | genotype | wt | ko | 0 | 0.0073 | -0.00492 | 0.01952 | 0.23 | ns |
| **B) Call duration (separated):** |  |  |  |  |  |  |  |  |  |
| **1. Descriptive Statistics:** |  |  |  |  |  |  |  |  |  |
| **USVtype** | **genotype** | **Mean** | **SD** | **N** |  |  |  |  |  |
| LFV | wt | 0.014807 | 0.00142 | 5 |  |  |  |  |  |
| LFV | ko | 0.016756 | 0.001295 | 6 |  |  |  |  |  |
| MFV | wt | 0.044092 | 0.019955 | 5 |  |  |  |  |  |
| MFV | ko | 0.014143 | 0.005678 | 6 |  |  |  |  |  |
| Noisy | wt | 0.026056 | 0.001432 | 5 |  |  |  |  |  |
| Noisy | ko | 0.0281 | 0.003362 | 6 |  |  |  |  |  |
| USV | wt | 0.038307 | 0.005063 | 5 |  |  |  |  |  |
| USV | ko | 0.011574 | 0.003061 | 6 |  |  |  |  |  |
| **2. Shapiro-Wilk Test** |  |  |  |  |  |  |  |  |  |
| **genotype** | **USVtype** | **Shapiro_p** |  |  |  |  |  |  |  |
| wt | LFV | 0.288081 |  |  |  |  |  |  |  |
| wt | MFV | 0.571287 |  |  |  |  |  |  |  |
| wt | Noisy | 0.460109 |  |  |  |  |  |  |  |
| wt | USV | 0.770452 |  |  |  |  |  |  |  |
| ko | LFV | 0.403642 |  |  |  |  |  |  |  |
| ko | MFV | 0.039922 |  |  |  |  |  |  |  |
| ko | Noisy | 0.157849 |  |  |  |  |  |  |  |
| ko | USV | 0.15412 |  |  |  |  |  |  |  |
| **3. Repeated measure ANOVA** |  |  |  |  |  |  |  |  |  |
| **Effect** | **DFn** | **DFd** | **F** | **p** | **p<.05** | **pes** |  |  |  |
| genotype | 1 | 9 | 22.785 | 0.001 | * | 0.717 |  |  |  |
| USVtype | 1.19 | 10.75 | 8.245 | 0.013 | * | 0.478 |  |  |  |
| genotype:USVtype | 1.19 | 10.75 | 18.366 | 0.000962 | * | 0.671 |  |  |  |
| **4. Tukey PostHoc** |  |  |  |  |  |  |  |  |  |
| **USVtype** | **term** | **group1** | **group2** | **null.value** | **estimate** | **conf.low** | **conf.high** | **p.adj** | **p.adj.signif** |
| LFV | genotype | wt | ko | 0 | 0.00195 | 9.73E-05 | 0.003802 | 0.0412 | * |
| MFV | genotype | wt | ko | 0 | -0.02995 | -0.04907 | -0.01083 | 0.00629 | ** |
| Noisy | genotype | wt | ko | 0 | 0.002044 | -0.00163 | 0.005717 | 0.24 | ns |
| USV | genotype | wt | ko | 0 | -0.02673 | -0.03231 | -0.02115 | 1.83E-06 | **** |
| **C) Bandwidth (united):** |  |  |  |  |  |  |  |  |  |
| **1. Descriptive Statistics:** |  |  |  |  |  |  |  |  |  |
| **USVtype** | **genotype** | **Mean** | **SD** | **N** |  |  |  |  |  |
| LFV | wt | 23.01517 | 12.27331 | 9 |  |  |  |  |  |
| LFV | ko | 19.44372 | 12.87636 | 11 |  |  |  |  |  |
| MFV | wt | 50.79775 | 19.25585 | 12 |  |  |  |  |  |
| MFV | ko | 46.58371 | 15.95366 | 11 |  |  |  |  |  |
| Noisy | wt | 52.12168 | 14.94172 | 3 |  |  |  |  |  |
| Noisy | ko | 61.51899 | 38.61958 | 10 |  |  |  |  |  |
| USV | wt | 21.93417 | 6.523997 | 13 |  |  |  |  |  |
| USV | ko | 20.09299 | 4.825892 | 13 |  |  |  |  |  |
| **2. Shapiro-Wilk Test** |  |  |  |  |  |  |  |  |  |
| **genotype** | **USVtype** | **Shapiro_p** |  |  |  |  |  |  |  |
| wt | LFV | 0.191118 |  |  |  |  |  |  |  |
| wt | MFV | 0.002117 |  |  |  |  |  |  |  |
| wt | Noisy | 0.629373 |  |  |  |  |  |  |  |
| wt | USV | 0.593958 |  |  |  |  |  |  |  |
| ko | LFV | 0.012379 |  |  |  |  |  |  |  |
| ko | MFV | 0.007564 |  |  |  |  |  |  |  |
| ko | Noisy | 0.142163 |  |  |  |  |  |  |  |
| ko | USV | 0.934142 |  |  |  |  |  |  |  |
| **3. Repeated measure ANOVA** |  |  |  |  |  |  |  |  |  |
| **Effect** | **DFn** | **DFd** | **F** | **p** | **p<.05** | **pes** |  |  |  |
| genotype | 1 | 6 | 0.013 | 0.913 |  | 0.002 |  |  |  |
| USVtype | 1.19 | 7.16 | 1.841 | 0.22 |  | 0.235 |  |  |  |
| genotype:USVtype | 1.19 | 7.16 | 1.098 | 0.344 |  | 0.155 |  |  |  |
| **4. Tukey PostHoc** |  |  |  |  |  |  |  |  |  |
| **USVtype** | **term** | **group1** | **group2** | **null.value** | **estimate** | **conf.low** | **conf.high** | **p.adj** | **p.adj.signif** |
| LFV | genotype | wt | ko | 0 | -3.57146 | -15.4808 | 8.337886 | 0.537 | ns |
| MFV | genotype | wt | ko | 0 | -4.21404 | -19.6312 | 11.20316 | 0.576 | ns |
| Noisy | genotype | wt | ko | 0 | 9.397308 | -42.0504 | 60.84505 | 0.695 | ns |
| USV | genotype | wt | ko | 0 | -1.84118 | -6.48634 | 2.803972 | 0.421 | ns |
| **C) Bandwidth (separated):** |  |  |  |  |  |  |  |  |  |
| **1. Descriptive Statistics:** |  |  |  |  |  |  |  |  |  |
| **USVtype** | **genotype** | **Mean** | **SD** | **N** |  |  |  |  |  |
| LFV | wt | 13.44402 | 3.261689 | 5 |  |  |  |  |  |
| LFV | ko | 19.759 | 2.107189 | 6 |  |  |  |  |  |
| MFV | wt | 34.89764 | 13.45872 | 5 |  |  |  |  |  |
| MFV | ko | 28.81846 | 7.753853 | 6 |  |  |  |  |  |
| Noisy | wt | 60.94004 | 6.727673 | 5 |  |  |  |  |  |
| Noisy | ko | 62.30928 | 21.06151 | 6 |  |  |  |  |  |
| USV | wt | 31.48624 | 2.179118 | 5 |  |  |  |  |  |
| USV | ko | 28.05096 | 7.13847 | 6 |  |  |  |  |  |
| **2. Shapiro-Wilk Test** |  |  |  |  |  |  |  |  |  |
| **genotype** | **USVtype** | **Shapiro_p** |  |  |  |  |  |  |  |
| wt | LFV | 0.456963 |  |  |  |  |  |  |  |
| wt | MFV | 0.11424 |  |  |  |  |  |  |  |
| wt | Noisy | 0.582819 |  |  |  |  |  |  |  |
| wt | USV | 0.56294 |  |  |  |  |  |  |  |
| ko | LFV | 0.639586 |  |  |  |  |  |  |  |
| ko | MFV | 0.230114 |  |  |  |  |  |  |  |
| ko | Noisy | 0.102319 |  |  |  |  |  |  |  |
| ko | USV | 0.076265 |  |  |  |  |  |  |  |
| **3. Repeated measure ANOVA** |  |  |  |  |  |  |  |  |  |
| **Effect** | **DFn** | **DFd** | **F** | **p** | **p<.05** | **pes** |  |  |  |
| genotype | 1 | 9 | 0.014 | 0.907 |  | 0.002 |  |  |  |
| USVtype | 1.98 | 17.78 | 45.834 | 1.02E-07 | * | 0.836 |  |  |  |
| genotype:USVtype | 1.98 | 17.78 | 0.947 | 0.405 |  | 0.095 |  |  |  |
| **4. Tukey PostHoc** |  |  |  |  |  |  |  |  |  |
| **USVtype** | **term** | **group1** | **group2** | **null.value** | **estimate** | **conf.low** | **conf.high** | **p.adj** | **p.adj.signif** |
| LFV | genotype | wt | ko | 0 | 6.314981 | 2.640667 | 9.989294 | 0.00369 | ** |
| MFV | genotype | wt | ko | 0 | -6.07918 | -20.6987 | 8.540337 | 0.371 | ns |
| Noisy | genotype | wt | ko | 0 | 1.369242 | -20.9948 | 23.73331 | 0.893 | ns |
| USV | genotype | wt | ko | 0 | -3.43528 | -10.9904 | 4.119823 | 0.331 | ns |
| **D) Attenuation (united):** |  |  |  |  |  |  |  |  |  |
| **1. Descriptive Statistics:** |  |  |  |  |  |  |  |  |  |
| **USVtype** | **genotype** | **Mean** | **SD** | **N** |  |  |  |  |  |
| LFV | wt | -50.8758 | 8.705385 | 9 |  |  |  |  |  |
| LFV | ko | -53.8479 | 7.968019 | 11 |  |  |  |  |  |
| MFV | wt | -58.3535 | 3.087718 | 12 |  |  |  |  |  |
| MFV | ko | -58.1996 | 2.973323 | 11 |  |  |  |  |  |
| Noisy | wt | -55.0945 | 1.711629 | 3 |  |  |  |  |  |
| Noisy | ko | -56.41 | 4.203503 | 10 |  |  |  |  |  |
| USV | wt | -59.7585 | 1.018375 | 13 |  |  |  |  |  |
| USV | ko | -59.5676 | 2.101251 | 13 |  |  |  |  |  |
| **2. Shapiro-Wilk Test** |  |  |  |  |  |  |  |  |  |
| **genotype** | **USVtype** | **Shapiro_p** |  |  |  |  |  |  |  |
| wt | LFV | 0.028832 |  |  |  |  |  |  |  |
| wt | MFV | 0.210447 |  |  |  |  |  |  |  |
| wt | Noisy | 0.998715 |  |  |  |  |  |  |  |
| wt | USV | 0.3376 |  |  |  |  |  |  |  |
| ko | LFV | 0.130082 |  |  |  |  |  |  |  |
| ko | MFV | 0.331045 |  |  |  |  |  |  |  |
| ko | Noisy | 0.702975 |  |  |  |  |  |  |  |
| ko | USV | 0.489191 |  |  |  |  |  |  |  |
| **3. Repeated measure ANOVA** |  |  |  |  |  |  |  |  |  |
| **Effect** | **DFn** | **DFd** | **F** | **p** | **p<.05** | **pes** |  |  |  |
| genotype | 1 | 6 | 1.11 | 0.333 |  | 0.156 |  |  |  |
| USVtype | 2.15 | 12.9 | 6.17 | 0.012 | * | 0.507 |  |  |  |
| genotype:USVtype | 2.15 | 12.9 | 0.687 | 0.53 |  | 0.103 |  |  |  |
| **4. Tukey PostHoc** |  |  |  |  |  |  |  |  |  |
| **USVtype** | **term** | **group1** | **group2** | **null.value** | **estimate** | **conf.low** | **conf.high** | **p.adj** | **p.adj.signif** |
| LFV | genotype | wt | ko | 0 | -2.97211 | -10.8134 | 4.869139 | 0.436 | ns |
| MFV | genotype | wt | ko | 0 | 0.153905 | -2.47966 | 2.78747 | 0.904 | ns |
| Noisy | genotype | wt | ko | 0 | -1.31552 | -6.92498 | 4.29395 | 0.616 | ns |
| USV | genotype | wt | ko | 0 | 0.190851 | -1.14577 | 1.527472 | 0.771 | ns |
| **D) Attenuation (separated):** |  |  |  |  |  |  |  |  |  |
| **1. Descriptive Statistics:** |  |  |  |  |  |  |  |  |  |
| **USVtype** | **genotype** | **Mean** | **SD** | **N** |  |  |  |  |  |
| LFV | wt | -55.3514 | 0.680899 | 5 |  |  |  |  |  |
| LFV | ko | -55.3831 | 0.669931 | 6 |  |  |  |  |  |
| MFV | wt | -49.1353 | 3.991162 | 5 |  |  |  |  |  |
| MFV | ko | -54.9718 | 1.357658 | 6 |  |  |  |  |  |
| Noisy | wt | -50.7178 | 0.808897 | 5 |  |  |  |  |  |
| Noisy | ko | -50.346 | 2.256027 | 6 |  |  |  |  |  |
| USV | wt | -50.5285 | 1.676038 | 5 |  |  |  |  |  |
| USV | ko | -55.6739 | 0.836591 | 6 |  |  |  |  |  |
| **2. Shapiro-Wilk Test** |  |  |  |  |  |  |  |  |  |
| **genotype** | **USVtype** | **Shapiro_p** |  |  |  |  |  |  |  |
| wt | LFV | 0.666348 |  |  |  |  |  |  |  |
| wt | MFV | 0.118996 |  |  |  |  |  |  |  |
| wt | Noisy | 0.058716 |  |  |  |  |  |  |  |
| wt | USV | 0.792287 |  |  |  |  |  |  |  |
| ko | LFV | 0.160089 |  |  |  |  |  |  |  |
| ko | MFV | 0.521942 |  |  |  |  |  |  |  |
| ko | Noisy | 0.612526 |  |  |  |  |  |  |  |
| ko | USV | 0.911522 |  |  |  |  |  |  |  |
| **3. Repeated measure ANOVA** |  |  |  |  |  |  |  |  |  |
| **Effect** | **DFn** | **DFd** | **F** | **p** | **p<.05** | **pes** |  |  |  |
| genotype | 1 | 9 | 15.037 | 0.004 | * | 0.626 |  |  |  |
| USVtype | 2.02 | 18.21 | 16.507 | 7.83E-05 | * | 0.647 |  |  |  |
| genotype:USVtype | 2.02 | 18.21 | 10.792 | 0.000787 | * | 0.545 |  |  |  |
| **4. Tukey PostHoc** |  |  |  |  |  |  |  |  |  |
| **USVtype** | **term** | **group1** | **group2** | **null.value** | **estimate** | **conf.low** | **conf.high** | **p.adj** | **p.adj.signif** |
| LFV | genotype | wt | ko | 0 | -0.03166 | -0.95604 | 0.892723 | 0.94 | ns |
| MFV | genotype | wt | ko | 0 | -5.83649 | -9.73592 | -1.93706 | 0.00805 | ** |
| Noisy | genotype | wt | ko | 0 | 0.371762 | -2.04717 | 2.790695 | 0.736 | ns |
| USV | genotype | wt | ko | 0 | -5.14544 | -6.89821 | -3.39267 | 9.47E-05 | **** |

Consistent with our previous findings in same-sex dyads, call duration was considerably longer during direct interaction than when the mice were separated (Fig. 3B). A major genotype dependent difference in call duration emerged when mice were separated by a divider. In this behavioral condition, MFVs and LFVs were both considerably shorter in FXS mice, whereas LFVs were slightly elongated in FXS mice compared to WT mice (separated: LFV: WT: 14.8 ± 1.4 ms, KO: 16.7 ± 1.3 ms, p = 0.04; MFV: WT: 44.1 ± 20 ms, KO: 14.1 ± 5.7 ms, p = 0.006; USV: WT: 38.3 ± 5, KO: 11.6 ± 3.1 ms, p < 0.0001) (Fig. 3B, Table 2). The bandwidth of calls differed only marginally between genotypes in the separated condition, reaching significance only for LFVs (LFV: WT: 13.4 ± 3.3 kHz, KO: 19.8 ± 2.1 kHz; p=0.004) (Fig. 3C, Table 2).

Lastly, we compared attenuation as a proxy for the relative loudness of the calls. Because of small differences in the experimental setup between the two behavioural conditions, attenuation cannot be directly compared across conditions. When mice were separated, both MFVs and USVs were significantly louder (less attenuated) in WT compared to FXS mice (MFV: WT: –49.1 ± 4 dB, KO: –-54.9 ± 1.4 dB, p = 0.008; USV: WT: –-50.5 ± 1.7 dB, KO: –55.7 ± 0.8 dB, p < 0.0001) whereas calls were equally loud when mice were together (Fig. 3D, Table 2). Taken together, call features differed primarily when the two mice were separated by a divider. In this behavioral condition, USVs with peak frequencies above 50 kHz were, on average, shorter and fainter in FXS mice compared to WT mice.

### Genotype dependent variations in call type occur only in separated mice

The non-gaussian distribution of individual call features as shown in Fig. 3 indicates that separating vocalizations exclusively based on peak frequency is insufficient to fully characterize differences in call features but needs further classification of calls in different call types. We therefore classified call types using the system originally established by Scattoni et al. 2008 which defines nine call types (see methods). These call types have mainly tonal components and occur mostly within all call classes separated by peak frequency. Two additional vocalization types, namely “squeaks” and “noisy,” have distinct features, such as peak frequencies around 4 kHz and harmonic structure for squeaks and distinct spectral features for noisy call. These calls have previously been associated with a distinct behavioral context (Ruat et al., 2022; Ghasemahmad et al., 2025). The nine tonal call types are distinguished based mainly on the frequency contour of the call and call duration. For our two data sets of the two behavioral conditions, call type classification was performed manually by a single trained observer blinded to the genotype and reviewed by a second trained observer.

The 10 tonal call types (see methods) were sampled and separated by peak frequency (LFV, MFV, USV) when mouse dyads were together (Fig.4A1) or when they were separated by a divider (Fig.4A2). Calls with frequency jumps (1-step. 2-step) and more frequency modulations (chevron, complex) are displayed in reddish/pinkish colors, whereas simple calls with none or only one frequency modulation are shown in blue and green colors. When united the majority of LFVs below 30 kHz were squeaks (displayed in orange) (Fig.4A1 *upper*), a call type that is regularly observed in mouse courtship behavior and is mainly emitted by the females (Finton et al., 2017). For both genotypes, 50% of the mice squeaked during courtship behavior. This was not surprising since in both behavioral settings, female mice were chosen to be a WT mouse. When mouse pairs were united most of the MFVs were so-called “1step” and “2step” vocalizations, indicating that the lower part of this vocalization was below 50kHz and was the loudest proportion of the call, whereas the higher part above 50 kHz was fainter (Fig.4A1, *middle*). When united, a similar distribution USV call types was emitted by both genotypes with the majority of calls being Chevron and Complex calls and fewer upward and downward calls and calls including frequency steps (Fig.4A1, *lower*).

When mice were separated the distribution of individual call types was similar for LFVs (Fig.4A2 *upper)*, but differed between genotypes for MFVs and USVs (Fig. 4A2 *middle and lower*). In FXS KO animals significantly fewer USVs were emitted. This included especially vocalizations with frequency steps (Fig.4A2, *lower*). This was further quantified in Fig. 5.

**Fig. 4.**
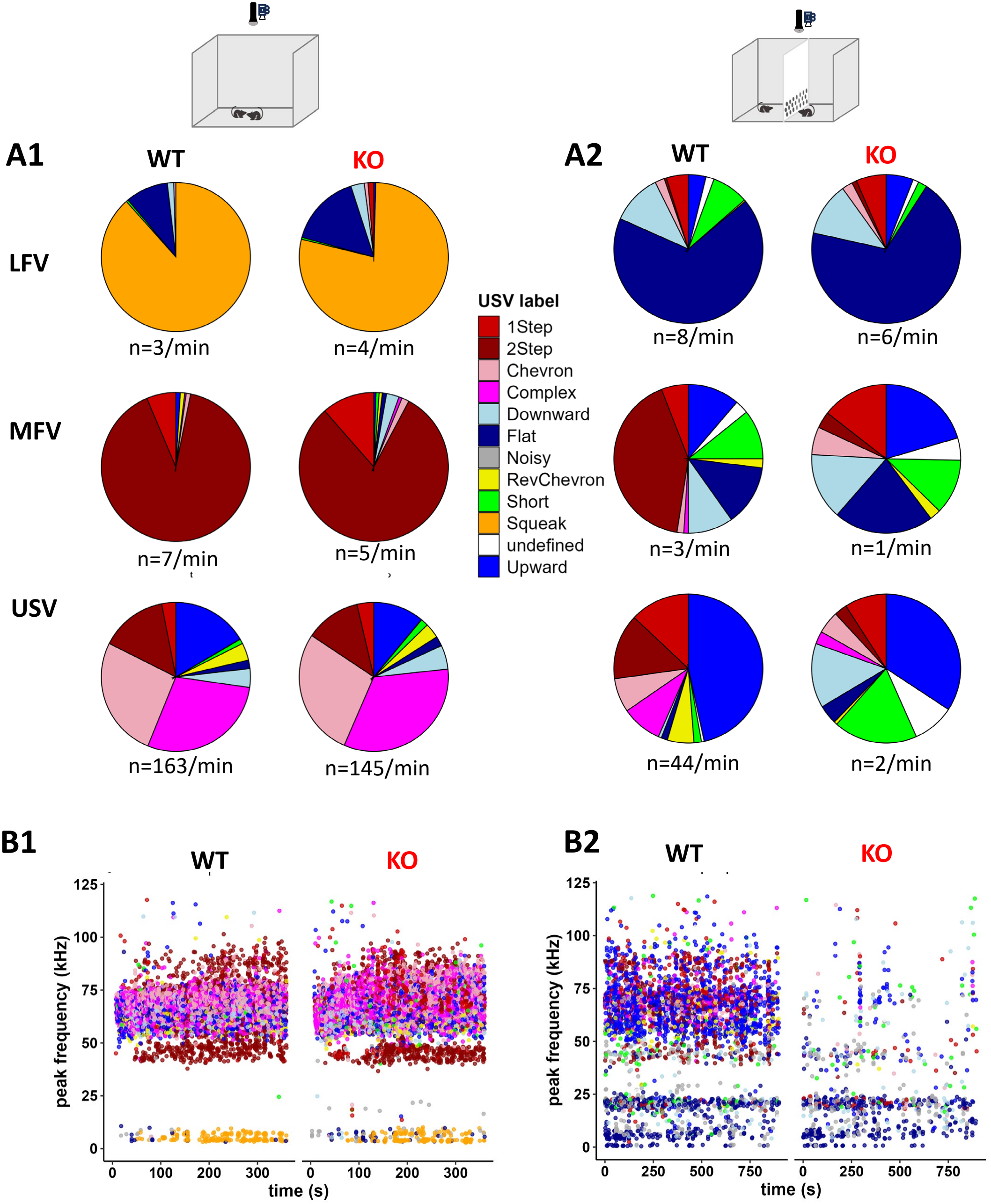
Genotype differences in vocal repertoire (classified for 11 different vocalization types when mice were united (*left panel*) or when separated (*right panel*). A1) Relative distribution of the 11 different call types for WT (left) and *Fmr1* KO mice (right) separated by call class (LFV, MFV, USV). Vocalizations with frequency jumps (1Step, 2Step) or multiple frequency modulations (Chevron, Complex, RevChevron are depicted in red/pink whereas simple calls without multiple Frequency modulations (flat, short, upward, downward) are labelled with green/blue. When united vocal repertoire of call classes was similar for both genotypes. A2) Vocal repertoire of 11 different call types for WT (left) and *Fmr1* KO (right) mice. Vocal repertoire contained more simple calls (in blue/green) when mice were separated. Vocal repertoire differed for MFVs and USVs between genotypes. B) Peak frequency versus experimental time for each call type with same colour code as in A. Distribution of vocal repertoire over experimental time was similar between genotypes when mice were united (B1) but was different when mice were separated by a divider (B2). MFVs with peak frequencies between 32 to 50 kHz contained clearly different vocalization types depending on experimental condition.

**Fig. 5.**
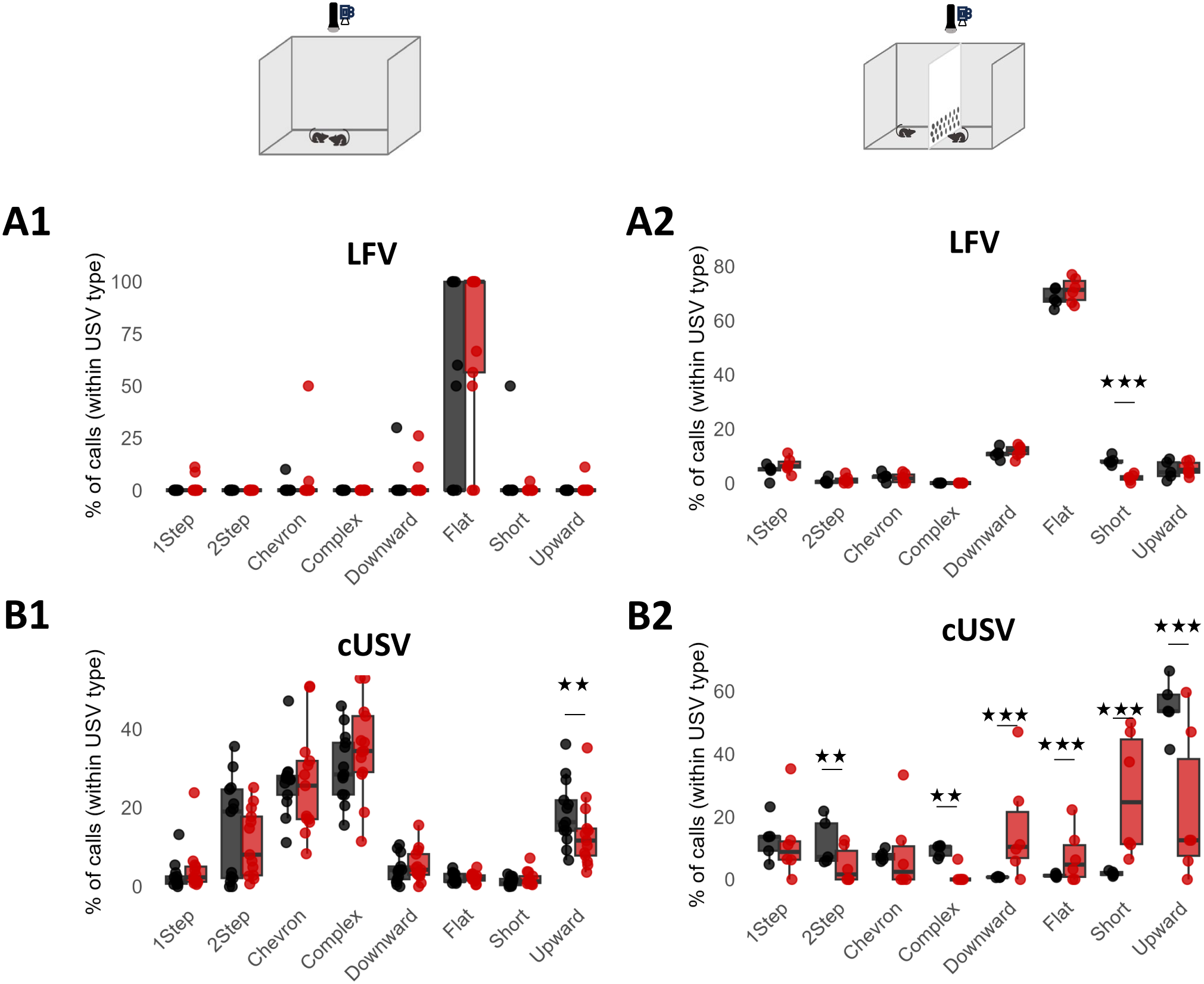
Quantification of vocal repertoire of the 8 most frequent vocalization types for WT (black) and *Fmr1* KO (red) mice when mice were united (left) or separated (right) separated by peak frequency such as low frequency vocalizations (LFV) in two different experimental conditions such as united (A1) and separated (A2). *** p<0.001 ** p<0.01, * p<0.05, Data were analysed using artANOVA with Tukey posthoc test. Complete statistical results are shown in Table 4.

Figure 4B illustrates the distribution of peak frequencies over the course of the experiment, with individual vocalizations color-coded by call type for WT (*left*) and Fmr1 KO mice (*right*) when mice were together (B1) or separated (B2) in the arena. The plots reveal that MFVs encompass distinct call types whose occurrence varies depending on the behavioral context. However, these call types appear to be distributed throughout the experimental period in both genotypes, without an evident temporal bias. Notably, most MFVs emitted when mice were united were classified as two-step vocalizations and therefore did not correspond to MFVs as previously defined. Consequently, MFVs and USVs were pooled into a single category, termed combined USVs (cUSVs), for subsequent plotting and statistical analyses.

To compare vocalization repertoires between genotypes, the number of calls of each type was normalized to the total number of calls within the corresponding vocalization class (LFVs or cUSVs) for each genotype and behavioral condition (Fig. 5, Table 3). When mice were united, all LFV types except flat vocalizations occurred only rarely and were therefore excluded from statistical analysis (Fig. 5A1). When mice were separated, analysis of the LFV repertoire revealed significant effects of call type and a significant interaction between call type and genotype. Post hoc comparisons identified a significant genotype difference only for short calls, which were emitted significantly less frequently by *Fmr1* KO mice compared to WT mice (Fig. 5A2, Table 4). Similar overall effects were observed for the cUSV repertoire. Post hoc comparisons revealed that two-step and complex calls were significantly more frequent in WT mice than in Fmr1 KO mice. In contrast, Fmr1 KO mice emitted significantly higher proportions of downward, flat, and shorts calls (Fig. 5B2, Table 4). In both behavioural conditions, Fmr1 KO mice emitted significantly fewer upward calls than WT mice for cUSVs (Fig. 5B1, Table 4).

**Table 3 (Fig. 5).**

| **A) Call types LFVs (united):** |  |  |  |  |  |  |  |
| **1. Descriptive statistics** |  |  |  |  |  |  |  |
| **USVtype** | **label** | **genotype** | **n** | **Mean_Percent** | **SD_Percent** |  |  |
|---|---|---|---|---|---|---|---|
| LFV | 1Step | wt | 13 | 0.00 | 0.00 |  |  |
| LFV | 1Step | ko | 13 | 1.52 | 3.75 |  |  |
| LFV | 2Step | wt | 13 | 0.00 | 0.00 |  |  |
| LFV | 2Step | ko | 13 | 0.00 | 0.00 |  |  |
| LFV | Chevron | wt | 13 | 0.77 | 2.77 |  |  |
| LFV | Chevron | ko | 13 | 4.18 | 13.82 |  |  |
| LFV | Complex | wt | 13 | 0.00 | 0.00 |  |  |
| LFV | Complex | ko | 13 | 0.00 | 0.00 |  |  |
| LFV | Downward | wt | 13 | 2.31 | 8.32 |  |  |
| LFV | Downward | ko | 13 | 2.86 | 7.62 |  |  |
| LFV | Flat | wt | 13 | 39.23 | 46.63 |  |  |
| LFV | Flat | ko | 13 | 74.86 | 37.95 |  |  |
| LFV | Short | wt | 13 | 3.85 | 13.87 |  |  |
| LFV | Short | ko | 13 | 0.33 | 1.21 |  |  |
| LFV | Upward | wt | 13 | 0.00 | 0.00 |  |  |
| LFV | Upward | ko | 13 | 0.85 | 3.08 |  |  |
| **2. ANOVA** |  |  |  |  |  |  |  |
| **Effect** | **Term** | **Df** | **Df.res** | **Sum Sq** | **Sum Sq.res** | **F value** | **Pr(>F)** |
| genotype | genotype | 1 | 192 | 319966.173 | 340813.346 | 180.255574 | 2.0465E-29 |
| label | label | 7 | 192 | 176889.923 | 229913.654 | 21.1028697 | 5.9341E-21 |
| genotype:label | genotype:label | 7 | 192 | 113259.75 | 359751.808 | 8.63526764 | 3.3581E-09 |
| **3. Posthoc emeans** |  |  |  |  |  |  |  |
| **contrast** | **label** | **estimate** | **SE** | **df** | **t.ratio** | **p.value** |  |
| wt - ko | 1Step | 67.8461538 | 16.9782999 | 192 | 3.9960511 | 9.1745E-05 |  |
| wt - ko | 2Step | 90 | 16.9782999 | 192 | 5.30088411 | 3.1481E-07 |  |
| wt - ko | Chevron | 75.5384615 | 16.9782999 | 192 | 4.44911812 | 1.4587E-05 |  |
| wt - ko | Complex | 90 | 16.9782999 | 192 | 5.30088411 | 3.1481E-07 |  |
| wt - ko | Downward | 66.6923077 | 16.9782999 | 192 | 3.92809105 | 0.00011935 |  |
| wt - ko | Flat | -58.7692308 | 16.9782999 | 192 | -3.46143202 | 0.0006622 |  |
| wt - ko | Short | 88.8461538 | 16.9782999 | 192 | 5.23292406 | 4.3494E-07 |  |
| wt - ko | Upward | 79.6923077 | 16.9782999 | 192 | 4.69377431 | 5.0908E-06 |  |
| **B) Call types cUSVs (separated):** |  |  |  |  |  |  |  |
| **1. Descriptive statistics** |  |  |  |  |  |  |  |
| **USVtype** | **label** | **genotype** | **n** | **Mean_Percent** | **SD_Percent** |  |  |
| USV | 1Step | wt | 13 | 2.69 | 3.48 |  |  |
| USV | 1Step | ko | 13 | 4.40 | 6.15 |  |  |
| USV | 2Step | wt | 13 | 14.23 | 12.96 |  |  |
| USV | 2Step | ko | 13 | 11.04 | 8.53 |  |  |
| USV | Chevron | wt | 13 | 26.36 | 8.15 |  |  |
| USV | Chevron | ko | 13 | 26.36 | 13.32 |  |  |
| USV | Complex | wt | 13 | 30.39 | 8.82 |  |  |
| USV | Complex | ko | 13 | 35.09 | 11.90 |  |  |
| USV | Downward | wt | 13 | 4.35 | 3.45 |  |  |
| USV | Downward | ko | 13 | 5.40 | 4.27 |  |  |
| USV | Flat | wt | 13 | 2.06 | 1.26 |  |  |
| USV | Flat | ko | 13 | 2.25 | 1.20 |  |  |
| USV | Short | wt | 13 | 1.22 | 1.07 |  |  |
| USV | Short | ko | 13 | 2.07 | 1.90 |  |  |
| USV | Upward | wt | 13 | 18.69 | 8.29 |  |  |
| USV | Upward | ko | 13 | 13.38 | 8.55 |  |  |
| **2. ANOVA** |  |  |  |  |  |  |  |
| **Effect** | **Term** | **Df** | **Df.res** | **Sum Sq** | **Sum Sq.res** | **F value** | **Pr(>F)** |
| genotype | genotype | 1 | 192 | 1098.48077 | 739542.269 | 0.28518763 | 0.5939388 |
| label | label | 7 | 192 | 507986.692 | 235441.654 | 59.1796271 | 1.2801E-44 |
| genotype:label | genotype:label | 7 | 192 | 33874.1346 | 707188.346 | 1.31382131 | 0.24560226 |
| **3. Posthoc emeans** |  |  |  |  |  |  |  |
| **contrast** | **label** | **estimate** | **SE** | **df** | **t.ratio** | **p.value** |  |
| wt - ko | 1Step | -18.1538462 | 23.8045653 | 192 | -0.76262036 | 0.44662574 |  |
| wt - ko | 2Step | 15.5384615 | 23.8045653 | 192 | 0.65275133 | 0.51469741 |  |
| wt - ko | Chevron | 12.4615385 | 23.8045653 | 192 | 0.52349364 | 0.60123446 |  |
| wt - ko | Complex | -40 | 23.8045653 | 192 | -1.68034995 | 0.09451546 |  |
| wt - ko | Downward | -10.5384615 | 23.8045653 | 192 | -0.44270758 | 0.6584756 |  |
| wt - ko | Flat | -6.23076923 | 23.8045653 | 192 | -0.26174682 | 0.79379723 |  |
| wt - ko | Short | -15.1538462 | 23.8045653 | 192 | -0.63659411 | 0.52514748 |  |
| wt - ko | Upward | 50.2307692 | 23.8045653 | 192 | 2.11013176 | 0.03614217 |  |
| **A) Call types LFVs (separated):** |  |  |  |  |  |  |  |
| **1. Descriptive statistics** |  |  |  |  |  |  |  |
| **USVtype** | **label** | **genotype** | **n** | **Mean_Percent** | **SD_Percent** |  |  |
| LFV | 1Step | wt | 5 | 4.47 | 2.65 |  |  |
| LFV | 1Step | ko | 6 | 6.71 | 2.83 |  |  |
| LFV | 2Step | wt | 5 | 0.77 | 1.06 |  |  |
| LFV | 2Step | ko | 6 | 1.22 | 1.40 |  |  |
| LFV | Chevron | wt | 5 | 2.29 | 1.59 |  |  |
| LFV | Chevron | ko | 6 | 1.85 | 1.76 |  |  |
| LFV | Complex | wt | 5 | 0.00 | 0.00 |  |  |
| LFV | Complex | ko | 6 | 0.00 | 0.00 |  |  |
| LFV | Downward | wt | 5 | 10.91 | 2.04 |  |  |
| LFV | Downward | ko | 6 | 11.73 | 2.27 |  |  |
| LFV | Flat | wt | 5 | 68.55 | 3.39 |  |  |
| LFV | Flat | ko | 6 | 71.24 | 4.63 |  |  |
| LFV | Short | wt | 5 | 8.23 | 1.61 |  |  |
| LFV | Short | ko | 6 | 1.90 | 1.29 |  |  |
| LFV | Upward | wt | 5 | 4.78 | 3.42 |  |  |
| LFV | Upward | ko | 6 | 5.34 | 2.54 |  |  |
| **2. ANOVA** |  |  |  |  |  |  |  |
| **Effect** | **Term** | **Df** | **Df.res** | **Sum Sq** | **Sum Sq.res** | **F value** | **Pr(>F)** |
| genotype | genotype | 1 | 72 | 24.2458333 | 55947.7333 | 0.03120234 | 0.86028567 |
| label | label | 7 | 72 | 47966.3621 | 8182.5 | 60.2955449 | 1.3873E-27 |
| genotype:label | genotype:label | 7 | 72 | 15344.3931 | 40991.2083 | 3.85029009 | 0.00130734 |
| **3. Posthoc emeans** |  |  |  |  |  |  |  |
| **contrast** | **label** | **estimate** | **SE** | **df** | **t.ratio** | **p.value** |  |
| wt - ko | 1Step | -22.7333333 | 14.448236 | 72 | -1.57343314 | 0.12000286 |  |
| wt - ko | 2Step | -8.73333333 | 14.448236 | 72 | -0.60445672 | 0.54744015 |  |
| wt - ko | Chevron | 8.86666667 | 14.448236 | 72 | 0.61368507 | 0.54135752 |  |
| wt - ko | Complex | -1.8097E-14 | 14.448236 | 72 | -1.2525E-15 | 1 |  |
| wt - ko | Downward | -12.5166667 | 14.448236 | 72 | -0.86631106 | 0.38919735 |  |
| wt - ko | Flat | -19.4666667 | 14.448236 | 72 | -1.34733864 | 0.1820961 |  |
| wt - ko | Short | 66.1666667 | 14.448236 | 72 | 4.57956713 | 1.9058E-05 |  |
| wt - ko | Upward | -6.63333333 | 14.448236 | 72 | -0.45911026 | 0.64753807 |  |
| **B) Call types cUSVs (separated):** |  |  |  |  |  |  |  |
| **1. Descriptive statistics** |  |  |  |  |  |  |  |
| **USVtype** | **label** | **genotype** | **n** | **Mean_Percent** | **SD_Percent** |  |  |
| USV | 1Step | wt | 5 | 12.88 | 6.82 |  |  |
| USV | 1Step | ko | 6 | 11.93 | 12.26 |  |  |
| USV | 2Step | wt | 5 | 11.69 | 7.60 |  |  |
| USV | 2Step | ko | 6 | 4.47 | 5.83 |  |  |
| USV | Chevron | wt | 5 | 7.55 | 1.72 |  |  |
| USV | Chevron | ko | 6 | 8.45 | 13.14 |  |  |
| USV | Complex | wt | 5 | 9.18 | 1.96 |  |  |
| USV | Complex | ko | 6 | 1.08 | 2.63 |  |  |
| USV | Downward | wt | 5 | 0.75 | 0.14 |  |  |
| USV | Downward | ko | 6 | 16.45 | 17.13 |  |  |
| USV | Flat | wt | 5 | 1.26 | 0.50 |  |  |
| USV | Flat | ko | 6 | 7.37 | 8.65 |  |  |
| USV | Short | wt | 5 | 1.88 | 0.75 |  |  |
| USV | Short | ko | 6 | 27.31 | 19.74 |  |  |
| USV | Upward | wt | 5 | 54.82 | 9.16 |  |  |
| USV | Upward | ko | 6 | 22.94 | 24.36 |  |  |
| **2. ANOVA** |  |  |  |  |  |  |  |
| **Effect** | **Term** | **Df** | **Df.res** | **Sum Sq** | **Sum Sq.res** | **F value** | **Pr(>F)** |
| genotype | genotype | 1 | 72 | 2059.93333 | 53355.1333 | 2.77977377 | 0.099806 |
| label | label | 7 | 72 | 20680.0348 | 33368.2 | 6.37460006 | 7.6741E-06 |
| genotype:label | genotype:label | 7 | 72 | 22319.7455 | 31551.8667 | 7.27609961 | 1.3854E-06 |
| **3. Posthoc emeans** |  |  |  |  |  |  |  |
| **contrast** | **label** | **estimate** | **SE** | **df** | **t.ratio** | **p.value** |  |
| wt - ko | 1Step | 9.06666667 | 12.6759932 | 72 | 0.71526282 | 0.47675971 |  |
| wt - ko | 2Step | 19.9333333 | 12.6759932 | 72 | 1.57252636 | 0.12021292 |  |
| wt - ko | Chevron | 10.3 | 12.6759932 | 72 | 0.81255961 | 0.41914922 |  |
| wt - ko | Complex | 32.2 | 12.6759932 | 72 | 2.54023488 | 0.0132354 |  |
| wt - ko | Downward | -39.8333333 | 12.6759932 | 72 | -3.14242307 | 0.00243277 |  |
| wt - ko | Flat | -13.6 | 12.6759932 | 72 | -1.07289424 | 0.28690143 |  |
| wt - ko | Short | -48.6666667 | 12.6759932 | 72 | -3.8392784 | 0.00026278 |  |
| wt - ko | Upward | 49.6666667 | 12.6759932 | 72 | 3.91816768 | 0.00020103 |  |

**Table 4 (Fig. 6).**

| **B1) Median Inter-call-intervall (ICI) united:** |  |  |  |  |  |  |  |
| **1. Descriptive Statistics:** |  |  |  |  |  |  |  |
| **genotype** | **Mean** | **SD** | **Median** | **IQR** | **Min** | **Max** | **N** |
|---|---|---|---|---|---|---|---|
| wt | 0.106819 | 0.01334 | 0.107216 | 0.020859 | 0.085404 | 0.125907 | 13 |
| ko | 0.118422 | 0.010647 | 0.118337 | 0.014143 | 0.100357 | 0.134437 | 13 |
| **2. Welch’s t-test** |  |  |  |  |  |  |  |
| **Test** | **Variable** | **Group1** | **Group2** | **t_statistic** | **Degrees_of_Freedom** | **P_value** |  |
| Welch's t-test | mean_ici_short | wt | ko | -2.45115 | 22.8751 | 0.022307 |  |
| **B2) Median Inter-call-intervall (ICI) separated:** |  |  |  |  |  |  |  |
| **1. Descriptive Statistics:** |  |  |  |  |  |  |  |
| **genotype** | **Mean** | **SD** | **Median** | **IQR** | **Min** | **Max** | **N** |
| wt | 0.086534 | 0.004852 | 0.088613 | 0.005025 | 0.078895 | 0.090775 | 5 |
| ko | 0.097666 | 0.00794 | 0.097963 | 0.009841 | 0.086656 | 0.108384 | 6 |
| **2. Welch’s t-test** |  |  |  |  |  |  |  |
| **Test** | **Variable** | **Group1** | **Group2** | **t_statistic** | **Degrees_of_Freedom** | **P_value** |  |
| Welch's t-test | mean_ici_short | wt | ko | -2.85389 | 8.381337 | 0.020364 |  |
| **C1) Call regularity (CV of ICI) united:** |  |  |  |  |  |  |  |
| **1. Descriptive Statistics:** |  |  |  |  |  |  |  |
| **genotype** | **Mean** | **SD** | **Median** | **IQR** | **Min** | **Max** | **N** |
| wt | 0.276746 | 0.036012 | 0.278104 | 0.027083 | 0.229528 | 0.374468 | 13 |
| ko | 0.288219 | 0.039904 | 0.287008 | 0.037963 | 0.234099 | 0.378259 | 13 |
| **2. Welch’s t-test** |  |  |  |  |  |  |  |
| **Test** | **Variable** | **Group1** | **Group2** | **t_statistic** | **Degrees_of_Freedom** | **P_value** |  |
| Welch's two-sample t-test | median_cv_ici | wt | ko | -0,76958 | 23,75163 | 0,449136 |  |
| **C2) Call regularity (CV of ICI) separated:** |  |  |  |  |  |  |  |
| **1. Descriptive Statistics:** |  |  |  |  |  |  |  |
| **genotype** | **Mean** | **SD** | **Median** | **IQR** | **Min** | **Max** | **N** |
| wt | 0,340288 | 0,045034 | 0,322867 | 0,052321 | 0,291438 | 0,403928 | 5 |
| ko | 0,284725 | 0,057035 | 0,275438 | 0,022937 | 0,221536 | 0,391262 | 6 |
| **2. Welch’s t-test** |  |  |  |  |  |  |  |
| **Test** | **Variable** | **Group1** | **Group2** | **t_statistic** | **Degrees_of_Freedom** | **P_value** |  |
| Welch's two-sample t-test | median_cv_ici | wt | ko | 1,804821 | 8,990107 | 0,104626 |  |
| **D1) Number of calls per bout united:** |  |  |  |  |  |  |  |
| **1. Descriptive Statistics:** |  |  |  |  |  |  |  |
| **genotype** | **Mean** | **SD** | **Median** | **IQR** | **Min** | **Max** | **N** |
| wt | 7.100243 | 2.073729 | 6.828125 | 2.920274 | 4.705882 | 11.5969 | 13 |
| ko | 5.97498 | 1.45938 | 5.973545 | 1.954952 | 4.220339 | 8.75 | 13 |
| **2. Welch’s t-test** |  |  |  |  |  |  |  |
| **Test** | **Variable** | **Group1** | **Group2** | **t_statistic** | **Degrees_of_Freedom** | **P_value** |  |
| Welch's t-test | mean_calls_per_bout | wt | ko | 1.599983 | 21.54501 | 0.124165 |  |
| **D2) Number of calls per bout separated:** |  |  |  |  |  |  |  |
| **1. Descriptive Statistics:** |  |  |  |  |  |  |  |
| **genotype** | **Mean** | **SD** | **Median** | **IQR** | **Min** | **Max** | **N** |
| wt | 5.293966 | 0.997174 | 4.976744 | 1.123077 | 4.393939 | 6.837607 | 5 |
| ko | 2.892627 | 0.377334 | 2.730263 | 0.484868 | 2.5 | 3.428571 | 6 |
| **2. Welch’s t-test** |  |  |  |  |  |  |  |
| **Test** | **Variable** | **Group1** | **Group2** | **t_statistic** | **Degrees_of_Freedom** | **P_value** |  |
| Welch's t-test | mean_calls_per_bout | wt | ko | 5.089669 | 4.955108 | 0.003902 |  |
| **E1) Proportion of calls in bouts united:** |  |  |  |  |  |  |  |
| **1. Descriptive Statistics:** |  |  |  |  |  |  |  |
| **genotype** | **Mean** | **SD** | **Median** | **IQR** | **Min** | **Max** | **N** |
| wt | 0.947825 | 0.025785 | 0.953271 | 0.018988 | 0.893387 | 0.982601 | 13 |
| ko | 0.91886 | 0.039322 | 0.934156 | 0.049311 | 0.84058 | 0.965116 | 13 |
| **2. Welch’s t-test** |  |  |  |  |  |  |  |
| **Test** | **Variable** | **Group1** | **Group2** | **t_statistic** | **Degrees_of_Freedom** | **P_value** |  |
| Welch's t-test | prop_bout | wt | ko | 2.220952 | 20.70923 | 0.037648 |  |
| **E2) Proportion of calls in bouts separated:** |  |  |  |  |  |  |  |
| **1. Descriptive Statistics:** |  |  |  |  |  |  |  |
| **genotype** | **Mean** | **SD** | **Median** | **IQR** | **Min** | **Max** | **N** |
| wt | 0.8617 | 0.060036 | 0.857143 | 0.09767 | 0.785714 | 0.922118 | 5 |
| ko | 0.594646 | 0.089993 | 0.592145 | 0.120135 | 0.495495 | 0.725275 | 6 |
| **2. Welch’s t-test** |  |  |  |  |  |  |  |
| **Test** | **Variable** | **Group1** | **Group2** | **t_statistic** | **Degrees_of_Freedom** | **P_value** |  |
| Welch's t-test | prop_bout | wt | ko | 5.868764 | 8.674132 | 0.000275 |  |

Overall, genotype dependent differences in call type number and repertoire were most apparent for USV calls when mice were separated, but not when they were united. These genotype-specific differences in vocal repertoire under separation conditions may indicate variations in dominance, seeking behavior and arousal between genotypes (Yang et al., 2013; Sangiamo et al., 2020). However, these finding should be interpreted with caution given the small sample sizes for many of the different call types.

### Bout structure is altered in FXS mice in both behavioral settings

A substantial proportion of mouse ultrasonic vocalizations occur in structured bouts (Holy and Guo 2005). These bouts typically comprise two to more than ten calls separated by short inter-call intervals (ICIs) (<250 ms), while intervals between bouts are considerably longer. Bouts can contain either repeated calls of the same type or mixtures of different call types, and their structure varies with the animal’s behavioural state and with genotype (Fischer & Hammerschmidt 2011, Ey et al, 2013). To investigate potential genotype-dependent differences in vocalization patterns, we compared the temporal organization and composition of all vocalization within bouts between WT and Fmr1 KO mice under both behavioural conditions. First, we analysed ICIs within bouts to assess their temporal structure. When mice were allowed to interact freely, the ICI distribution was slightly shifted toward longer intervals in Fmr1 KO mice (Fig.6A1). Accordingly, median ICIs within bouts (<250 ms) were significantly longer in Fmr1 KO mice than in WT mice (WT: 107 ± 13 ms; KO: 118 ± 11 ms; p < 0.02, Welch’s t-test; Fig. 6B1). This genotype difference persisted when mice were separated by a divider (WT: 89 ± 5 ms; KO: 98 ± 8 ms; p = 0.02, Welch’s t-test; Fig. 6B2).

**Fig. 6.**
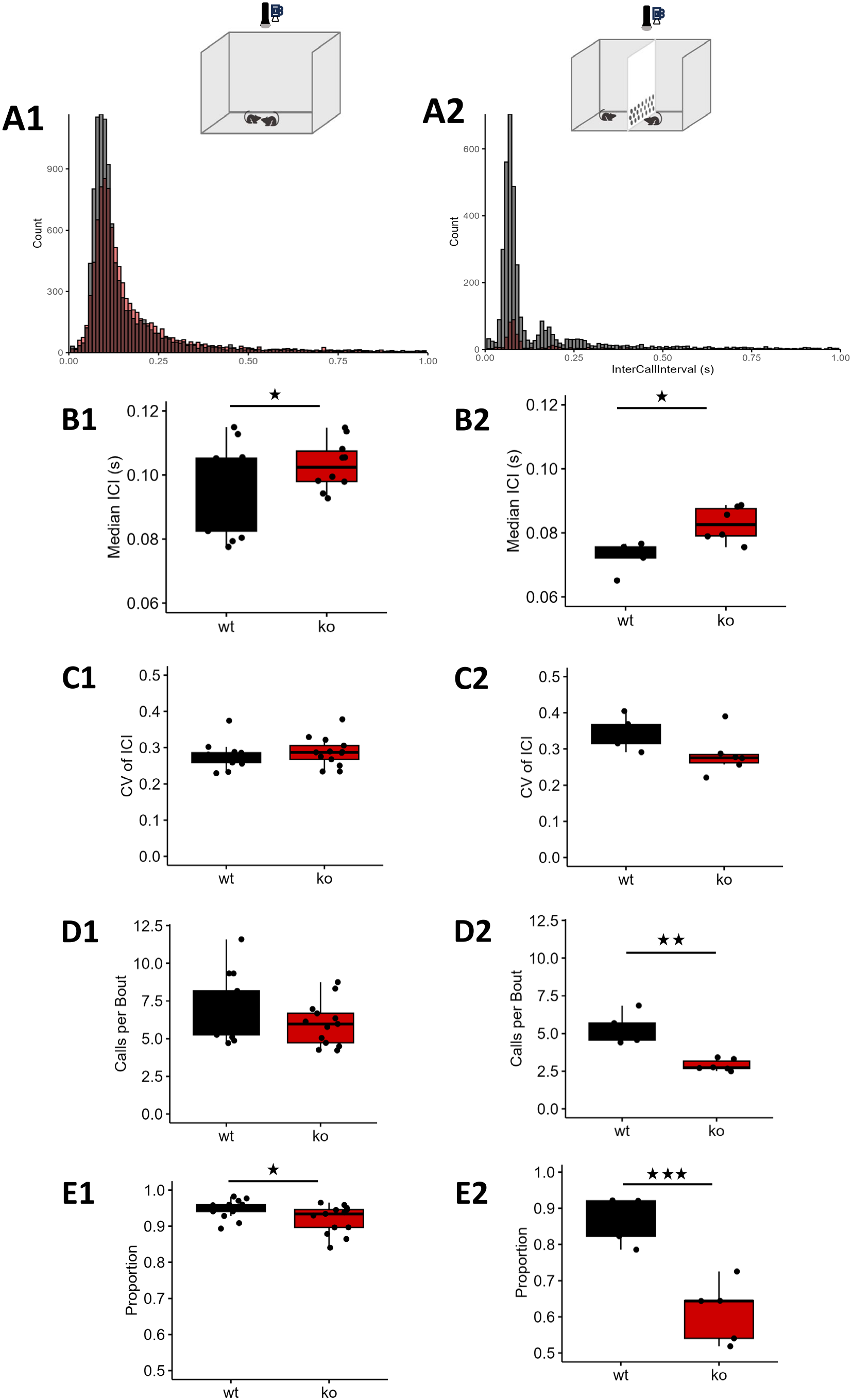
Temporal organization of vocalizations within bouts. A) Distribution of Intercall intervals (ICIs) of all calls with ICIs less than 1 s for WT (black) and *Fmr1* KO (red) animals for animals united (A1) and separated (A2). B) Median ICI is significantly larger in WT and *Fmr1* KO mice for both experimental conditions. C) Coefficient of variation, as a proxy for temporal regularity, was not dependent on genotype for both experimental conditions. The number of calls per bout (D) and the proportion of call in bouts (E) is significantly smaller in *Fmr1* KO compared to WT mice. Data were analysed with Welch’s t-test or Wilcoxon-test depending on normality distribution. Each dot represents the average of one mouse dyad. *** p<0.001 ** p<0.01, * p<0.05 Complete statistics is shown in Table 5.

To assess the regularity of call timing within bouts, we calculated the coefficient of variation (CV) of ICIs. No significant genotype differences were observed under either behavioral condition, whether mice were separated (WT: 0.34 ± 0.05; KO: 0.28 ± 0.06; p = 0.10) or united (WT: 0.28 ± 0.04; KO: 0.29 ± 0.04; p = 0.45, Welch’s t-test; Fig. 6C1,2).

We next examined the number of calls per bout and the proportion of calls occurring within bouts. When mice were separated, Fmr1 KO mice emitted significantly fewer calls per bout than WT mice (WT: 5.3 ± 1.0; KO: 2.9 ± 0.4; p = 0.004, Welch’s t-test; Fig. 6D2). In addition, the proportion of calls occurring within bouts was significantly lower in Fmr1 KO mice (WT: 0.86 ± 0.06; KO: 0.59 ± 0.09; p < 0.001, Welch’s t-test; Fig. 6E2). When mice were united, the number of calls per bout did not differ significantly between genotypes (WT: 7.1 ± 2.1; KO: 6.0 ± 1.5; p = 0.12, Welch’s t-test; Fig. 6D1). However, the proportion of calls occurring within bouts remained significantly lower in Fmr1 KO mice than in WT mice (WT: 0.95 ± 0.03; KO: 0.92 ± 0.04; p = 0.04; Welch’s t-test; Fig. 6E1).

Together, these findings indicate that *Fmr1* KO mice exhibit longer inter-call intervals and reduced vocalization bout organization, particularly when social interaction is restricted, while the temporal variability of calls within bouts remains largely unaffected. Detailed statistical results are provided in Table 4.

### Sequence of call types within bouts is altered in FXS mice during separation

The sequence of call types within bouts reflects the variability of syllable composition and use and may contribute to the communicative meaning of vocal behavior. While syllable (or call type) sequencing has been extensively analyzed in bird and linked to specific behaviors (Mol et al. 2017), comparatively little is known about the role of call type sequencing in mouse social communication and how it may be affected in ASD mouse models. To investigate the genotype-dependent differences in vocal sequencing, call-type transition matrices were constructed from vocalizations occurring within bouts when mice were united (Fig.7A1) or separated (Fig.7A2).

To quantify the complexity and predictability of vocal sequence structures, Shannon entropy was calculated for each animal based on its transition probability matrices (Fig. 7B1,2, Table 5). Shannon entropy measures the uncertainty of state transitions and was analysed separately for each animal before being summarized by behavioural condition and genotype. Only when mice were separated, Fmr1 KO mice exhibited significantly lower Shannon entropy than WT mice (WT: 4.9 ± 0.4; KO: 3.3 ± 0.37; p = 0.0001, Welch’s t-test; Fig. 7B1, Table 5), indicating more predictable and less diverse call-type transitions. In contrast, the proportion of self-transitions, the consecutive repetitions of the same call type, did not differ significantly between genotypes under either behavioural condition (Fig. 7C1,2, Table 5). These findings suggest that the reduced sequence entropy observed in Fmr1 KO mice during separation is not primarily driven by increased repetition of individual call types but may reflect alterations in transitions between different call types. However, the relatively low occurrence of several call types within bouts during separation limits the interpretation of these findings.

**Fig. 7.**
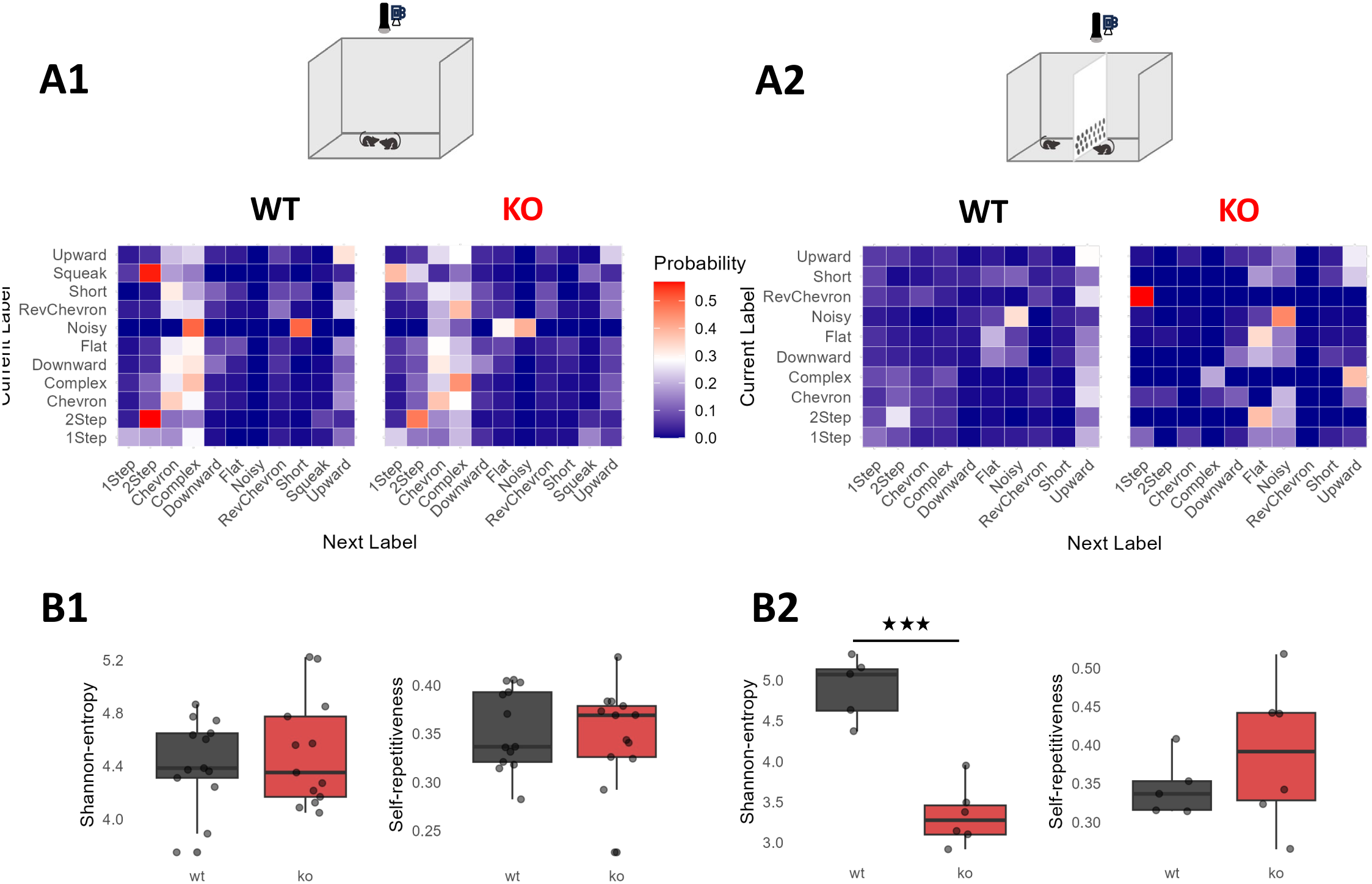
Temporal organization of call types within bouts. A) Heat map of transition probabilities of 10 different call types (Label) combined for all tonal call classes (LFV MFV, USV) and noisy vocalizations for WT (left, n=x) and *Fmr1* KO (right, n=x)) mice for mice united (A1) or separated. B) Average Shannon entropy and Self-repetiveness of call types for WT (black) and *Fmr1* KO (red) mice when mice were united (B1) or separated (B2). Each dot represents the average of one mouse dyad. *** p<0.001 Data were analyzed using Welch’s t-test. Complete statistical results are reported in Table 6

**Table 5 (Fig. 7).**

| **C) Shannon entropy and self-repetition (united):** |  |  |  |  |  |  |  |  |
| **1. Welch’s t-test:** |  |  |  |  |  |  |  |  |
| **variable** | **method** | **t_or_W** | **df** | **p_value** | **mean_wt** | **sd_wt** | **mean_ko** | **sd_ko** |
|---|---|---|---|---|---|---|---|---|
| shannon_entropy | t-test | -0,4593 | 23,0636 | 0,6503 | 4,4286 | 0,3343 | 4,4960 | 0,4101 |
| self_repetitiveness | t-test | 0,2802 | 23,2346 | 0,7818 | 0,3545 | 0,0419 | 0,3494 | 0,0503 |
| **D) Shannon entropy and self-repetition (separated):** |  |  |  |  |  |  |  |  |
| **1. Welch’s t-test** |  |  |  |  |  |  |  |  |
| **variable** | **method** | **t_or_W** | **df** | **p_value** | **mean_wt** | **sd_wt** | **mean_ko** | **sd_ko** |
| shannon_entropy | t-test | 6,7854 | 8,3928 | 0,0001 | 4,9040 | 0,3939 | 3,3318 | 0,3687 |
| self_repetitiveness | t-test | -1,0216 | 6,8838 | 0,3415 | 0,3458 | 0,0387 | 0,3888 | 0,0939 |

## Discussion

Communication deficits are a core feature of people with Fragile X Syndrome (FXS). To better understand the underlying mechanisms, vocalization features and compositions were analysed in a number of Fragile X mouse models; however, each study examined animals under different behavioural conditions (Rotschafer et al., 2012; Gholizadeh et al., 2014; Oddi et al., 2015; Belagodu et al., 2016; Hodges et al., 2017). The present study directly compares genotype effects across two distinct social conditions: direct male-female interaction and male-female interaction across a perforated divider that allows sensory exchange but restricts physical contact. This comparison revealed a pronounced context-dependent genotype effect on vocal behaviour. Specifically, a striking shift in peak frequency emerged only when mouse pairs were separated by the divider. Under this condition, FXS mouse pairs produced vocalizations predominantly in the frequency range around or below 30 kHz, whereas WT mice emitted a mixture of ultrasonic vocalizations (USVs) and calls around or below 30 kHz. When mice were allowed to interact freely, both genotypes primarily produced USVs with peak frequencies above 50 kHz, and genotype differences were limited to subtle variations in the temporal structure of vocalization bouts.

In addition to this frequency shift, several other vocal parameters differed between genotypes in the separated condition. Vocalizations produced by FXS mice were shorter in duration and exhibited lower amplitude. Moreover, FXS mice produced fewer spectrally complex calls, reflected in a higher proportion of downward-modulated USVs and a reduced proportion of upward-modulated calls. Vocal production was also less organized at the bout level: fewer calls were emitted per bout, and each bout contained a smaller number of calls. Consistent with these changes, the sequencing of call types within bouts was less diverse, as indicated by reduced entropy values. Together, these findings extend previous work on vocal communication in FXS mice by demonstrating that genotype-dependent alterations in vocal output are strongly influenced by behavioural context. In particular, conditions that restrict physical interaction appear to unmask deficits in both the spectral and temporal organization of vocalizations in FXS mice. This context dependence suggests that altered social communication in Fragile X syndrome may become most apparent under conditions in which direct social feedback is limited.

### Social context influences the number and types of emitted USVs: comparison to studies on FXS mice and other ASD mouse models

Our main finding was a marked reduction in USV emissions in FXS mice compared to WT controls, specifically under conditions where mice were separated by a perforated divider. This paradigm allowed olfactory, auditory, and visual communication while largely preventing somatosensory contact, thereby allowing social signalling in the absence of physical interaction. Previous studies investigating vocalization deficits in FXS mice during mating-related behaviour reported mixed genotype effects on USV call rate depending on the experimental context. Most studies recording vocalizations in FXS mice during direct male–female interaction exhibited reduced USVs (Rotschafer et al., 2012; Gholizadeh et al., 2014; Toledo et al., 2019), whereas no significant genotype effect was observed when male exposure was limited to female urine scent (Hodges et al., 2017). Apart from alterations in call number, genotype-dependent effects on additional USV features, such as peak frequency, duration, call intensity and syllable types have been reported in FXS mice (Belagodu et al., 2016) whereas others have not observed such differences (Oddi et al., 2015). While these findings appear inconsistent with our results, direct comparisons across studies remain challenging because of substantial differences in FXS mouse strains, behavioural paradigms, and analytical methodologies in all of these studies. Nevertheless, all these observations suggest that the impact of FXS on vocal communication may depend strongly on the sensory and social context in which communication occurs.

Among ASD mouse models, the three SHANK models (SHANK1, SHANK2, and SHANK3), together with Fragile X models, are among the most extensively studied with regard to ASD-related vocalization deficits during adult social interactions. In particular, the Shank2(ProSAP1) mouse has been investigated in considerable detail in adult interaction paradigms. Female SHANK2 mice exhibit a reduced number of vocalizations during female-female interaction (Schmeisser et al., 2012). In addition to these quantitative differences, the vocal repertoire of female dyads contained more short call and less complex calls while call sequencing remained largely unaffected. Furthermore, mutant mice emitted calls with shorter duration and approximately 5kHz lower peak frequency as compared to control mice (Wöhr 2014, Ey et al., 2013). Another ASD mouse model, the Del+ mouse carrying a deletion of the homologous 1611.2 chromosomic region, also showed reduced number of USVs with significantly shorter duration and smaller frequency range during same-sex encounters (Rusu et al., 2023). Interestingly, mice of this genotype emitted more USVs when they were not interacting whereas vocal output during direct physical contact was reduced accompanied by an overall reduction of interaction time. These findings differ from our observations in FXS mice, which showed reduced USV emissions primarily under separated conditions but not during direct interaction. Nevertheless, both studies support the idea that behavioural context critically modulates vocal communication deficits in several ASD mouse models. In this regard, long-term recordings across different social contexts may be essential to capture the full spectrum of communication abnormalities associated with the distinct ASD-related genotypes.

### Predominance of low frequency and noisy vocalizations in FXS mice when separated

Despite several similarities to our findings, including reduced USV call number and decreased call complexity of USVs under specific conditions, previous studies on vocalizations on ASD mouse models do not report any evidence for vocalizations in the frequency range below 30 kHz or broad-band vocalizations with noisy features. While this discrepancy may partially reflect differences in behavioural paradigms, they are more likely caused by methodological differences. In many cases, the analysis pipeline employed a 30 kHz high-pass filter, which excluded all sounds below this frequency threshold from detection and analysis, and is only reported in some cases (de Chaumont et al., 2019; Toledo et al., 2019; Vogel et al., 2019). Consequently, low-frequency vocalizations comparable to those identified in our study would not have been captured.

What do these low frequency and noisy vocalizations mean for social communication of FXS mice? Our previous study on same sex male and female mouse dyads showed that separation of mice by a perforated divider evoked predominantly vocalizations in the frequency spectrum below 32kHz and noisy vocalizations, whereas the same mouse dyads emitted mainly USVs with direct physical contact (Breslav et al., 2026).

These mouse vocalizations in a frequency below 32 kHz non-tonal vocalizations with noisy features have previously been associated with negative behavioural settings, such as restraint, isolation and seeking behaviour (Grimsley et al., 2016; Yamauchi et al., 2022; Ghasemahmad et al., 2025). However, application of the anxiolytic drug Buspiron, did not reduce or alter the low frequency vocalization emission in our previous study with separated same sex dyads, indicating that anxiety is not the predominant emotion during this behaviour (Breslav et al., 2026). Another likely explanation is that neurons in the hypothalamic preoptic nucleus, which are activated by social isolation, modulate vocalization output dependent and social context (Liu et al., 2025). These neurons project to several areas in the brain involved in the modulation of vocalizations such as the lateral septum, the habenula and the bed nucleus of the stria terminalis as well the periaqueductal grey (Tschida et al., 2019; Michael et al., 2020; Chen et al., 2021). Moreover activation of the neurons depends on social touch and either separating mice by a divider similar to our paradigm or pharmacological blocking of peripheral social touch receptors had similar effects (Liu et al., 2025). This indicates that the lack of social touch may be a key driver in shifting vocalizations to lower frequencies when mice are isolated by perforated wall. Previous studies indicate that processing of social touch in the brain is disturbed in FXS mice (Chari et al., 2025). However, to further understand why FXS mice reduce the emission of USVs while maintaining the number of vocalizations below 32kHz and noisy vocalizations, further clarification is required regarding first the specific behavioural contexts in which these vocalizations are produced and second the neural circuits underlying this transition between different vocalization type.

### Neural circuits underlying social context dependent vocalization behaviour: implications for FXS mice

During separation, vocalizations of FXS mice were lower in frequency and shorter in duration, and both USV call types and their sequencing differed compared with WT mice. These changes in acoustic structure and timing likely reflect alterations in brain circuits that control social motivation, respiration, and vocal motor output. In mice, vocal production is regulated by neural circuits that integrate sensory cues, mainly odors and sounds, and is gated by hypothalamic nuclei that project to midbrain regions, including motor areas of the periaqueductal grey (PAG) (Chen et al., 2019; Xiao et al., 2023). Neurons in the lateral preoptic area (LPOA) of the hypothalamus can directly disinhibit PAG circuits, which increases the production of vocalizations and enhances their loudness and complexity (Chen et al., 2021). In this way, LPOA neurons regulate key features of vocal output, including loudness, bout duration, and persistence, which are important for conveying affective state and arousal to the listener. The activity of LPOA neurons is modulated by estrogen receptor (ERα) signalling, which regulates social and reproductive behaviours. Although the contribution of ERα signalling to hypothalamic vocalization circuits in FXS syndrome remains unexplored, altered ERα receptor synaptic signalling has been implicated in *Fmr1* KO mice, where disrupted ERα-caveolin-1 coupling contributes to impaired synaptic plasticity and behavioural abnormalities (Yang et al., 2015). Since ERα signalling regulates social behaviour, sensory processing and hypothalamic function, alterations in the estrogen-dependent modulation of LPOA circuits may represent one potential mechanism through which FMRP deficiency influences context-dependent vocal output. Further studies on these circuits in FXS mice may help to better understand the neural mechanisms underlying impaired vocal communication in this mouse model. All these studies exclusively addressed the regulation of USV output. Specific neurons in the PAG, the *Nts*^+^ RAm neurons scale the dominant frequency of mouse calls (Veerakumar et al., 2023), and may be another target of vocal production distortions in FXS mice related to social context.

Genotype-dependent differences in sensory processing and especially odor processing may be another underlying reason for the observed changes in vocalization pattern in FXS mice. *Fmr1* KO males spent significantly less time sniffing female urine odor compared to WT males, which may reflect reduced sensory input to vocalization controlling brain areas (Tuma et al., 2025). When mice are separated by a divider, male mice receive only little somatosensory input on their mating partner whereas the sense of smell most likely dominates.

Consistent with this framework, the reduced frequency, shorter duration, and decreased complexity of vocalizations observed in FXS mice during separation may reflect diminished recruitment or altered modulation of hypothalamic–PAG circuits under conditions of limited social feedback or alternatively be caused by altered sensory processing when FMRP is absent in the brain.

### Conclusions and future directions

Given the strong influence of social context on the detection of communication phenotypes in FXS models experimental design appears to play a critical role the extent to which communication deficits are identified in ASD mouse models. This is particularly relevant for pre-clinical drug screening where reliable genotype-dependent effects are essential for reliable outcome measured. Assessing vocalization behaviour across various social conditions may therefore provide additional insight into the efficacy and context-specific effects of candidate drug. Moreover, identifying context-specific deficits in vocal behaviour may help future studies to more precisely detect dysfunction within the neural circuits and brain regions underlying altered social communication.

## Author contributions

Conceptualization: T.B., U.K; Methodology: T.B., D.B., U.K.; Investigation: J.F., T.B., D.B., V.B., U.K.; Formal Analysis: J.F., T.B., D.B., V.B., U.K.; Data Curation: J.F., U.K.; Visualization: J.F., U.K.; Resources: U.K.; Writing – original draft: U.K.; Writing – review & editing: J.F., T.B., D.B., U.K.; Supervision: T.B., U.K.; Project administration: T.B., U.K.; Funding acquisition: J.F., T.B., U.K.

